# C1orf54 is a binding receptor for human coronavirus OC43 and other embecoviruses

**DOI:** 10.64898/2026.12.19.774783

**Authors:** Amélie Wileveau, Marc Carrascosa-Sáez, Caterina Prelli Bozzo, Delphine Planas, Isabelle Staropoli, Léa Verhaeghe, Cyril Planchais, Inès Marechal, Eva Thuillier, Florence Guivel-Benhassine, Alejandro De Cruz, Désirée Valente, Guillaume Mousseau, Marine Le Berre, Federica Perrone, Irène Misguich, Julie Cathala, Andrea Cottignies-Calamarte, Catherine Blanc, Françoise Porrot, Bettina S. Trüeb, Antonia Schönert, Christos Chrysanthou, Iván Andreu-Moreno, Matthieu Prot, Martin Deijs, Ali Amara, Anna Pepe, Timothée Bruel, Nicoletta Casartelli, Julian Buchrieser, Lia van der Hoek, Etienne Simon-Lorière, Hugo Mouquet, Volker Thiel, Thierry Heidmann, Ignacio Fernández, Jeanne Postal, Jérémy Dufloo, Rafael Sanjuán, Olivier Schwartz

**Affiliations:** Virus & Immunity Unit, Institut Pasteur, Université de Paris Cité, Paris, France; Institute for Integrative Systems Biology, CSIC-Universitat de València, Paterna, València, Spain; Université Paris Cité and Université Sorbonne Paris Nord, Inserm, IAME, F-75018 Paris, France; Humoral Immunology Unit, Institut Pasteur, Université de Paris Cité, Paris, France; Membrane Traffic and Pathogenesis Unit, Institut Pasteur, Université de Paris Cité, CNRS UMR 3691, Paris, France; Viroxis, Gustave Roussy, Villejuif, France; Structural Virology Unit, Institut Pasteur, Université de Paris Cité, CNRS UMR 3569, Paris, France; Pasteur-TheraVectys Joint Lab, Institut Pasteur, Université de Paris Cité, Paris, France; Multidisciplinary Center for Infectious Diseases, University of Bern, Bern, Switzerland; G5 Evolutionary Genomics of RNA Viruses, Institut Pasteur, Paris, France; Amsterdam Institute for Infection and Immunity, Amsterdam, The Netherlands; Department of Medical Microbiology and Infection Prevention, Amsterdam UMC, Laboratory of Experimental Virology, University of Amsterdam, 1105 AZ Amsterdam, Netherlands; Biology and Pathogenesis of Viral Infection team, Inserm UMR 1342, Saint-Louis Research Institute, Université Paris Cité, Paris, France; Molecular Physiology and Pathology of Infectious and Endogenous Retroviruses, Gustave Roussy, CNRS UMR 9196, Villejuif, France

## Abstract

Embecoviruses are a subgenus of betacoronaviruses that infect a range of mammals and include the human seasonal coronaviruses OC43 and HKU1. In humans, these viruses are associated with respiratory tract infections and rare neurological complications, whereas animal embecoviruses also cause enteric, hepatic, and neurologic diseases. The spikes of OC43 and HKU1 bind host cells through 9-O-acetylated sialic acids ^1–4^ ^5,6^ before engaging distinct proteins for fusion: HKU1 uses TMPRSS2 ^7^, whereas the entry receptor for OC43 remains unknown. Here, we identify C1orf54, a poorly characterized protein, as a critical entry factor for OC43 and other embecoviruses. C1orf54 directly binds OC43 spike glycoprotein in a sialic acid-dependent manner, promotes viral fusion, and increases the infectivity of pseudoviruses and clinical viral isolates by 800-fold. C1orf54 knockout or blocking by antibodies inhibits OC43 infection of cells naturally expressing this protein, including human iPSC-derived astrocytes. C1orf54 also mediates binding and fusion of spikes from 7 animal embecoviruses. Our findings reveal a conserved evolutionary strategy among embecoviruses, which share a specific sialylated protein to dock onto target cells. C1orf54 may therefore be considered a broad binding receptor for embecoviruses.

## Main

Embecoviruses form a phylogenetically distinct group of coronaviruses of medical and veterinary importance, including the seasonal human coronaviruses (HCoVs) OC43 and HKU1, bovine coronavirus (BCoV), porcine hemagglutinating encephalomyelitis virus (PHEV), and equine coronavirus (ECoV) ^8^ ^9^ ^10^. OC43 is among the most prevalent human coronaviruses and is responsible for a substantial global burden of seasonal upper and lower respiratory tract diseases, causing mainly common cold, but also more severe outcomes including bronchitis, pneumonia and rare cases of encephalitis in immunocompromised and elderly patients ^8^ ^5^. Like other embecoviruses, OC43 cell entry is initiated by the homotrimeric spike (S) glycoprotein, whose S1 N-terminal domain (NTD) engages α2,8 linked N-acetyl-9-O-acetylated sialic acid (9-O-Ac-Sia) through a conserved binding groove ^1–4,11^ ^12^ ^5,6^. This low-affinity interaction is thought to concentrate virions at the cell surface prior to productive entry ^1,2^. Membrane fusion is subsequently driven by the S2 subunit following proteolytic priming by the serine protease TMPRSS2 or endosomal cathepsins ^13^ ^14^. High-affinity protein receptors have been identified for six of the seven human coronaviruses: angiotensin-converting enzyme 2 (ACE2) for SARS-CoV, SARS-CoV-2 and NL63 ^14–16^, dipeptidyl peptidase-4 (DPP4/CD26) for MERS-CoV ^17^, aminopeptidase N (APN/CD13) for 229E ^18^ and TMPRSS2 for HKU1 ^7^. By contrast, OC43 has no known proteinaceous receptor.

Embecoviruses are defined by the presence of a hemagglutinin-esterase (HE) gene that is absent in other betacoronaviruses ^1,19^. HE encodes a surface glycoprotein that functions as a receptor-destroying enzyme, cleaving the O-acetyl ester bond from 9-O-Ac-Sia on cell-surface glycoconjugates ^19^. HE also displays a lectin activity that has been attenuated in human embecoviruses relative to their animal counterparts, likely reflecting adaptation to the human sialoglycome ^1,5,19^.

Sialic acids are displayed on the cell surface through N- and O-linked glycan chains on glycoproteins, and on the ceramide-anchored oligosaccharide head group of ganglioside glycolipids ^20^ ^21^ ^6^. In the respiratory tract, the dominant sialylated scaffolds are the gel-forming secreted mucins MUC5AC and MUC5B in the mucus layer, and the membrane-tethered mucins MUC1, MUC4 and MUC16 ^22,23^. These glycoconjugates play dual roles in infection: acting as low-affinity attachment platforms that retain virions near the epithelial surface while functioning as competitive decoy sinks ^20^ ^19^. The HE enzyme prevents virion trapping in mucus ^1,19^. Beyond mucins, the existence of specific sialylated glycoproteins that may constitute embecovirus attachment factors and drive viral entry in respiratory or other tissues has not been reported.

Here, using cell-cell fusion assays, infections with pseudovirus and clinical isolates, and *in vitro* binding tests, we identify C1orf54 as a sialylated protein acting as a functional binding receptor for OC43 and other embecoviruses.

## Isolation of OC43 clinical strains

The commonly used laboratory-adapted OC43 strain VR1558 (referred to here as OC43-Lab) differs from clinical isolates in its cell entry route and tropism in culture. OC43-Lab enters by endocytosis and grows in most human cell lines but not in primary respiratory cultures, whereas clinical isolates enter cells by fusion at the membrane and replicate only in differentiated respiratory epithelium ^24^ ^5^. We isolated one OC43 virus from a nasal swab of an individual suffering from a respiratory tract infection. To this end, we used primary human bronchial epithelial cells (HBECs) differentiated at the air/liquid interface (ALI). We observed an increase of OC43 viral RNA in apical culture supernatants after one passage, with concentrations peaking at 1x10^6^ viral RNA copies/μL at 2 days post-infection (pi) (Extended Data Fig. 1a). Metagenomic sequencing of the supernatant identified one viral strain (that we termed OC43-Clin1) and no other virus was detected. We also generated an infectious clone of another OC43 clinical strain ^25^, that we engineered to express monomeric NeonGreen (mNG) instead of NS5a (OC43-Clin2). As expected, OC43-Clin1 and OC43-Clin2 did not detectably grow in the human cell lines tested (Caco2, HRT18 and M14 cells) but remained infectious in primary airway epithelium, whereas OC43-Lab displayed the opposite phenotype (Extended Data Fig. 1b). As reported ^5^, two stretches of about 5 amino-acids flanking the carbohydrate-binding site were present in OC43-Clin1 and OC43-Clin2 NTD and absent in OC43-Lab (Extended Data Fig. 1c). The three viral strains belonged to distinct OC43 lineages (Extended Data Fig. 1d). We also generated spike-encoding plasmids for the three strains and confirmed spike expression upon transient transfection (Extended Data Fig. 1e).

## C1orf54 triggers OC43 spike fusion

To identify proteins involved in entry of OC43 and other embecoviruses, we developed a 293T cell-cell fusion screening assay using cells expressing the spike cocultured with cells expressing genes from a library containing 14,595 human ORFs, displayed in 163 pools of about 90 ORFs ^26,27^ (Extended Data Fig. 2a). We tested three different embecovirus spikes: OC43-Lab, OC43-Clin1 and ECoV. After analysis of the positive pool, we identified a unique protein which strongly enhanced ECoV spike fusion (Extended Data Fig. 2b). This protein, termed C1orf54 (chromosome 1 open reading frame 54), remains mostly uncharacterized. C1orf54 did not give a positive signal in the initial screening performed with OC43 spikes, probably because of low sensitivity of the assay. However, in secondary tests, transient expression of C1orf54 in 293T cells robustly enhanced syncytia formed by OC43-Lab, OC43-Clin1 and OC43-Clin2 spikes (Fig. 1a, Extended Data Fig. 3b). We then examined the effect of C1orf54 on HKU1 and SARS-CoV-2. With HKU1, cell-cell fusion was efficiently triggered by TMPRSS2 and modestly enhanced by C1orf54. There was no additive effect of C1orf54 on TMPRSS2-mediated HKU1 fusion. In contrast, SARS-CoV-2 fusion occurred only with ACE2 and was insensitive to C1orf54. C1orf54 did not impact surface levels of TMPRSS2 and ACE2 (Extended Data Fig. 3a). Thus, C1orf54 enhances fusion mediated by the spikes of OC43, ECoV and to a lower extent HKU1.

**Figure 1.**
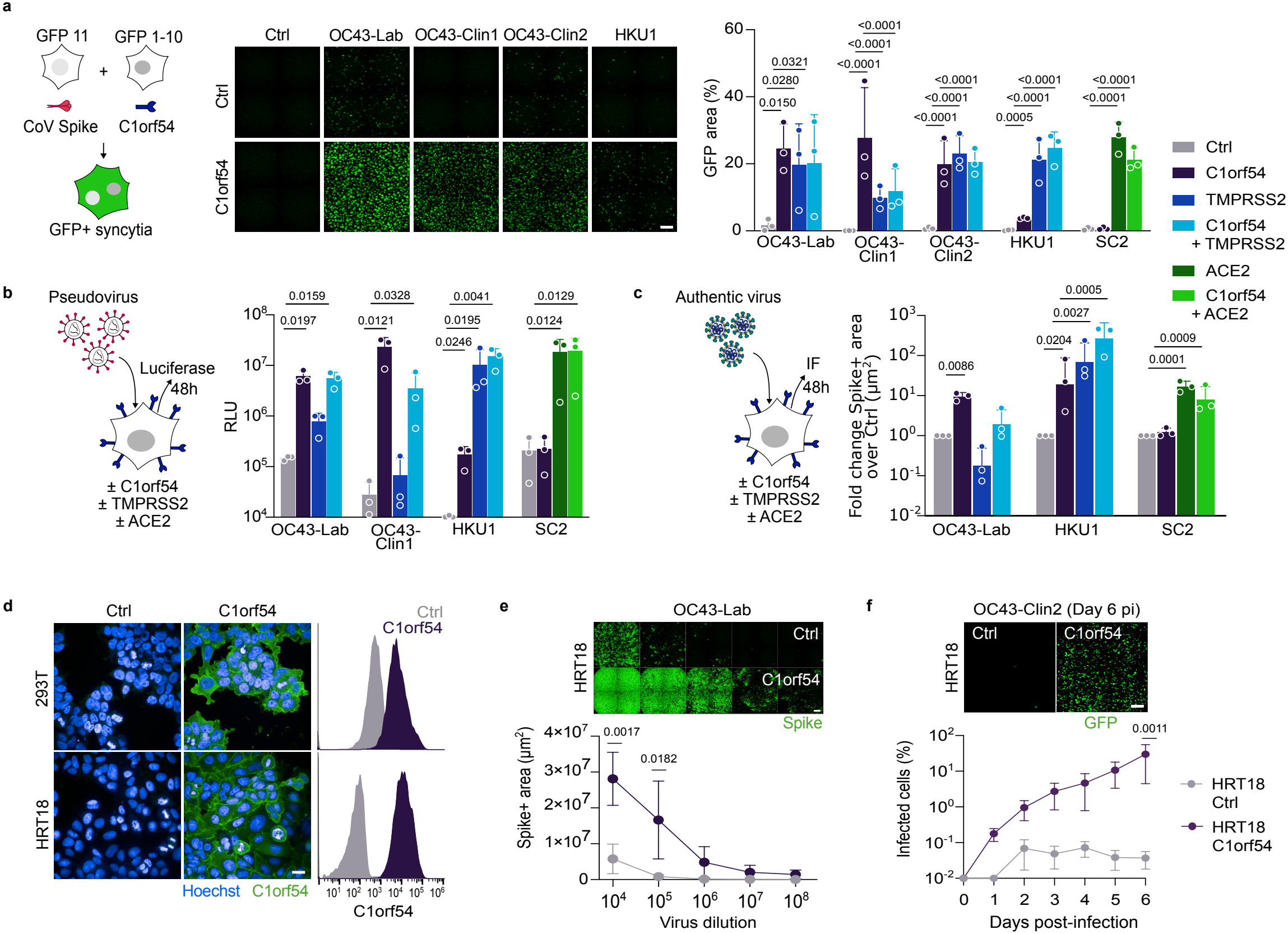
C1orf54 is an OC43 entry factor. **a. C1orf54 triggers OC43 spike fusion.** 293T GFP 11 cells were transfected with either control (Ctrl), OC43-Lab, -Clin1, -Clin2, HKU1A or SARS-CoV-2 (SC2) spike plasmids. 293T GFP 1-10 cells were transfected with Ctrl, C1orf54, TMPRSS2 or ACE2 plasmids. 293T GFP 1-10 and GFP11 cells were mixed and fusion was quantified after 24h by measuring the GFP area. Experimental design (left), representative images (middle), quantification (right). **b. C1orf54 supports OC43 pseudovirus entry.** 293T cells transfected with Ctrl, C1orf54, TMPRSS2 or ACE2 plasmids were infected with luciferase-encoding pseudovirus carrying indicated spikes. Experimental design (left), luciferase activity at 48 h post-infection (pi) in relative light units (RLU) (right). **c. C1orf54 supports OC43 virus replication.** 293T cells transfected with indicated plasmids were infected with authentic OC43-Lab, HKU1A or SARS-CoV-2. Infection was quantified by IF (spike+ area) at 48h pi. Experimental design (left), infection normalized to Ctrl-transfected cells (right). **d. Design of cell lines stably expressing C1orf54.** 293T and HRT18 cells were transduced with Ctrl or C1orf54 vectors. Cells were stained with anti-C1orf54 polyclonal antibody (pAb) and analyzed by IF (left) and flow cytometry (right). **e. OC43-Lab infection of HRT18 cells.** HRT18-Ctrl and HRT18-C1orf54 cells were infected with OC43-Lab at indicated dilutions. Representative image of infected cells (top), spike+ area at 48h pi (bottom). **f. OC43-Clin2 infection of HRT18 cells.** HRT18-Ctrl and HRT18-C1orf54 cells were infected with OC43-Clin2. Representative image of infection at Day 6 pi (top), percentage of infected cells at indicated days pi (bottom). **Statistical analysis. a-b-c.** One-way ANOVA on log-transformed data with Dunnett’s multiple comparisons compared to Ctrl, performed per spike or virus. **e-f.** Two-way ANOVA with Šidák’s multiple comparison test compared to Ctrl. Data are mean ± SD of n=3 independent experiments. **a-e-f.** Scale bar: 400 μm**. d.** Scale bar: 20 μm.

## C1orf54 supports OC43 infection

We generated single-cycle lentiviral particles pseudotyped with OC43 spikes to investigate the role of C1orf54 in viral entry (Fig. 1b). OC43 pseudoviruses did not efficiently infect parental 293T cells, generating a signal comparable to a control pseudovirus lacking any envelope protein (Extended Data Fig 3c). Transient expression of C1orf54 enabled high viral entry (40- and 800-fold increase with OC43-Lab and OC43-Clin1, respectively). OC43-Clin2 pseudovirus was not infectious, for reasons that remain to be determined, but may be linked to a poor incorporation or conformation of its spike on the particles. C1orf54 triggered the entry of HKU1 pseudovirus (10-fold increase), albeit less efficiently than TMPRSS2, and was inactive on SARS-CoV-2 pseudovirus.

We then asked whether C1orf54 may enable replication of authentic viruses (Fig. 1c). In transiently transfected 293T cells, the protein enhanced OC43-Lab and HKU1A infection but did not allow SARS-CoV-2 infection. To characterize the impact of C1orf54 on OC43 replication kinetics, we generated by lentiviral transduction HRT18 cells stably expressing the protein. We selected this cell line since it has been used to study OC43-Lab replication ^28^ ^29^. Immunofluorescence (IF) and flow cytometry with commercial anti-C1orf54 polyclonal antibodies (pAbs) demonstrated that the protein was highly expressed on HRT18-C1orf54 cells but was not detected in cells transduced with a control vector (HRT18-Ctrl cells) (Fig. 1d). As expected, HRT18-Ctrl cells were sensitive to OC43-Lab, yet the presence of C1orf54 enhanced infection by 100-fold (Fig. 1e). Strikingly, OC43-Clin2 efficiently replicated in HRT18-C1orf54 cells, with 40% of infected cells at day 6 post-infection (pi), and a viral titer reaching up to 2x10^6^ TCID50/ml in the supernatants, whereas HRT18-Ctrl cells were poorly sensitive to this virus (Fig. 1f). OC43-Clin1 also efficiently infected HRT18-C1orf54 cells (Extended Data Fig. 3e). We next generated 293T-C1orf54 cells (Fig. 1d) that were highly sensitive to OC43-Lab when compared to 293T-Ctrl cells (Extended Data Fig. 3d). Thus, C1orf54 allows efficient replication of lab-adapted and clinical OC43 strains in cell lines.

## C1orf54 is a GPI-anchored sialylated protein

C1orf54 is a 14-kDa protein of 131 amino acids, expressed at low levels in different organs, including lungs, brain, kidney, as well as in myeloid cells, mainly macrophages and dendritic cell subtypes ^30^. Its only known role is pro-repair in kidney tubular epithelium after injury ^31^. Since C1orf54 has no transmembrane domain, we asked whether a Glycosylphosphatidylinositol (GPI)-anchor mediates its localization at the plasma membrane. We designed C1orf54 molecules carrying either the GPI motif of the Thy1 protein (C1orf54-Thy1) or the transmembrane domain of ACE2 (C1orf54-ACE2) (Fig. 2a, Extended Data Fig. 4a). Both proteins were expressed on 293T cells upon transient transfection and supported OC43-Clin1 pseudovirus entry. Phospholipase C (PLC) reduced C1orf54 and C1orf54-Thy1 surface levels and inhibited pseudovirus entry but was inactive against C1orf54-ACE2. We also deleted the 25 c-terminal residues of C1orf54 putatively involved in GPI-anchoring (C1orf54-ΔGPI). The protein was no longer detected at the surface and did not allow OC43 pseudovirus entry. PLC also decreased C1orf54 at the surface of 293T-C1orf54 cells (Fig. 2c).

**Figure 2.**
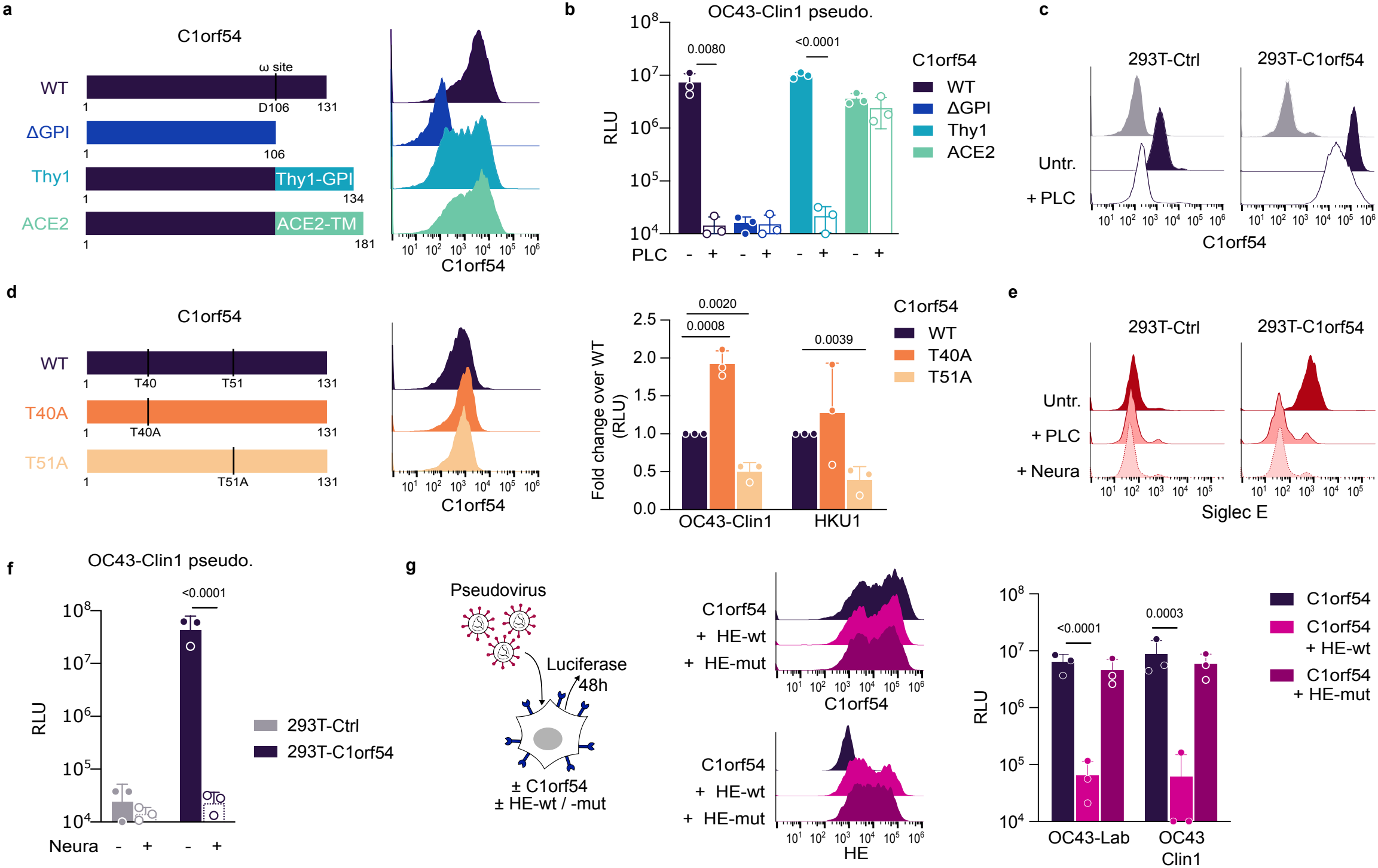
C1orf54 is a GPI-anchored sialylated protein. **a. Surface expression of C1orf54 mutants.** C1orf54 is a 131 amino-acid (aa) protein harboring an ω site at residue D106 potentially involved in GPI anchoring. ΔGPI mutant: deleted of c-ter domain (last 25 aa). C1orf54-Thy1: c-ter domain replaced by the Thy1 GPI anchor. C1orf54-ACE2-TM: c-ter domain replaced by the ACE2 transmembrane (TM) domain (left). Surface expression of C1orf54 constructs in transfected 293T cells assessed by flow cytometry (right). **b. C1orf54 mutants and OC43-Clin1 pseudovirus entry.** 293T cells transfected with C1orf54 mutants were infected with OC43-Clin1 pseudovirus. Infection was quantified by measuring luciferase activity (RLU) at 48h pi. Cells were treated or not with Phospholipase C (PLC) before infection. **c. PLC decreases C1orf54 at the cell surface.** 293T-Ctrl or -C1orf54 cells were treated or not with PLC, and C1orf54 surface levels were measured by flow cytometry using anti-C1orf54 pAb or control isotype (grey). **d. Mutation of two potential glycosylation sites in C1orf54.** C1orf54 T40A and T51A mutants were generated (left) and their surface expression was assessed by flow cytometry (middle). 293T-cells expressing indicated proteins were infected with OC43-Clin1 and HKU1A pseudoviruses. Infection was quantified at 48 h pi (RLU) (right). **e. PLC and neuraminidase abrogate Siglec E binding to C1orf54.** 293T-Ctrl or C1orf54 cells were treated with PLC, neuraminidase or mock. Binding of Siglec E, that recognizes terminal sialic acids on glycosylated molecules, was assessed by flow cytometry. **f. Neuraminidase inhibit OC43-Clin1 pseudovirus entry.** 293T-Ctrl or -C1orf54 cells treated or not with neuraminidase were infected with OC43-Clin1 pseudovirus. Infection was quantified at 48 h pi (RLU). **g. Role of 9-O-acetylations in C1orf54-mediated entry.** 293T cells were transfected with plasmids encoding C1orf54 and OC43 Hemagglutinin Esterase (HE-wt) or catalytically inactive mutant (HE-mut). Experimental design (left). C1orf54 and HE surface localization assessed by flow cytometry (middle). Cells were infected with OC43-Lab or OC43-Clin1 pseudoviruses. Infection was quantified at 48 h pi (RLU). **Statistical analysis. b,f.** Two-way ANOVA on log-transformed data with Šidák’s multiple comparisons **d.** One-way ANOVA on log-transformed data with Dunnett’s multiple comparisons compared to C1orf54 WT. **g.** One-way ANOVA on log-transformed data with Dunnett’s multiple comparisons compared to C1orf54 without HE. Data are representative of n=3 independent experiments (flow cytometry) or are mean ± SD of n=3 independent experiments (infection).

Little is known about the glycosylation/sialylation state of C1orf54. Glycosmos and Glygen portals ^32^ ^33^ list C1orf54 as potentially bearing O-linked glycans at residues Threonine 40 (T40) and/or 51 (T51) and no N-glycosylation sites. We designed C1orf54-T40A and C1orf54-T51A mutants, which were normally expressed at the cell surface (Fig. 2d, Extended Data Fig. 4c). OC43-Clin1 pseudovirus entry was partly decreased with C1orf54-T51A, whereas C1orf54-T40A displayed the opposite phenotype. HKU1 pseudovirus was also less infectious with C1orf54-T51A. Future work will help understanding the role of other Threonine residues and their potential glycosylation in the function of C1orf54.

We analyzed the role of sialic acids in C1orf54-mediated OC43 entry (Fig. 2e-f, Extended Data Fig. 4d). We stained 293T cells with Siglec E, which recognizes terminal sialic acids on glycosylated molecules, with a preference for α2,8-linked disialic acid / polysialic acid ^34^. It also binds α2,3- and weaklier α2,6-linked sialylated glycans. The presence of C1orf54 strongly increased Siglec E binding. PLC inhibited this binding, suggesting that C1orf54 is a sialylated protein. We then treated 293T-C1orf54 cells with neuraminidase, which digests (α2,3), (α2,6) and (α2,8) linked sialic acids. Neuraminidase decreased Siglec E binding and sensitivity to OC43-Clin1 pseudovirus.

We then asked whether C1orf54-mediated OC43 entry was dependent on 9-O-acetylations, by using OC43 HE, which removes this moiety on target molecules ^1,19^ (Fig. 2g, Extended Data Fig. 4e-g). We transiently co-expressed in 293T cells C1orf54 with either a wild-type or catalytically inactive OC43 HE (HE-wt or HE-mut, respectively). HE did not affect the surface levels of C1orf54, HE-wt and HE-mut were similarly expressed at the cell surface and only HE-wt displayed an enzymatic activity ^1^ ^35^. HE-wt and not HE-mut abrogated C1orf54-induced cell sensitivity to OC43-Lab and OC43-Clin1 pseudoviruses. Thus, 9-O-acetylated sialic acids displayed by C1orf54 are necessary to trigger OC43 entry.

We examined whether other proteins reported to be sialylated may also mediate OC43 entry. We selected MUC1 and MUCL1, two membrane proteins of the mucin family ^23^, as well as Neuropilin 2 (NRP2), an ACE2 auxiliary factor allowing SARS-CoV-2 entry ^36^ ^37^, the GPI-anchored CEACAM6 adhesion molecule ^38^, NCAM1, a polysialylated protein involved in entry of rabies and adenovirus ^39^ and the GPI-anchored sialomucin CD24 ^40^. We included TMPRSS2 as a control. Transient transfection in 293T cells led to surface expression of the different proteins, as assessed by flow cytometry (Extended Data Fig. 5a). C1orf54 was the only protein triggering OC43-Clin1 pseudovirus entry. These results indicate that protein sialylation is necessary but not sufficient for OC43 receptor function.

## OC43 spike binds C1orf54

In embecoviruses, the N-terminal domain (NTD, also called domain A or S1^A) of the spike glycoprotein is the attachment module for 9-O-Ac-Sia ^2,3^. Cryo-EM of the OC43 spike in complex with 9-O-Ac-Sia revealed a sialoglycan-binding groove at the periphery of domain A, containing two hydrophobic pockets and the Trp90 (W90) central residue ^2^. Substituting W90 with Alanine (A) abrogates binding of domain A to 9-O-Ac-Sia and viral entry ^2–4^. We asked whether the OC43 NTD was involved in the interaction with C1orf54. To this aim, we designed a reverse system in which C1orf54 is displayed on pseudoviral particles (C1orf54 pseudovirus) and viral spikes are expressed at the surface of target cells (Fig. 3a). We mutated the central W residue in OC43-Lab (W90A), OC43-Clin1 (W94A) and HKU1 B (W89A) spikes and assessed their ability to mediate C1orf54 pseudovirus entry. The three wt spikes and their mutants were similarly expressed at the plasma membrane upon transient transfection (Fig 3a, Extended Data Fig. 6a). The wt spikes efficiently triggered C1orf54 pseudovirus entry (Fig. 3a). This effect was reduced with the mutants, suggesting that OC43 and HKU1 spikes interact with the sialylated moiety of C1orf54 through their NTD binding groove.

**Figure 3.**
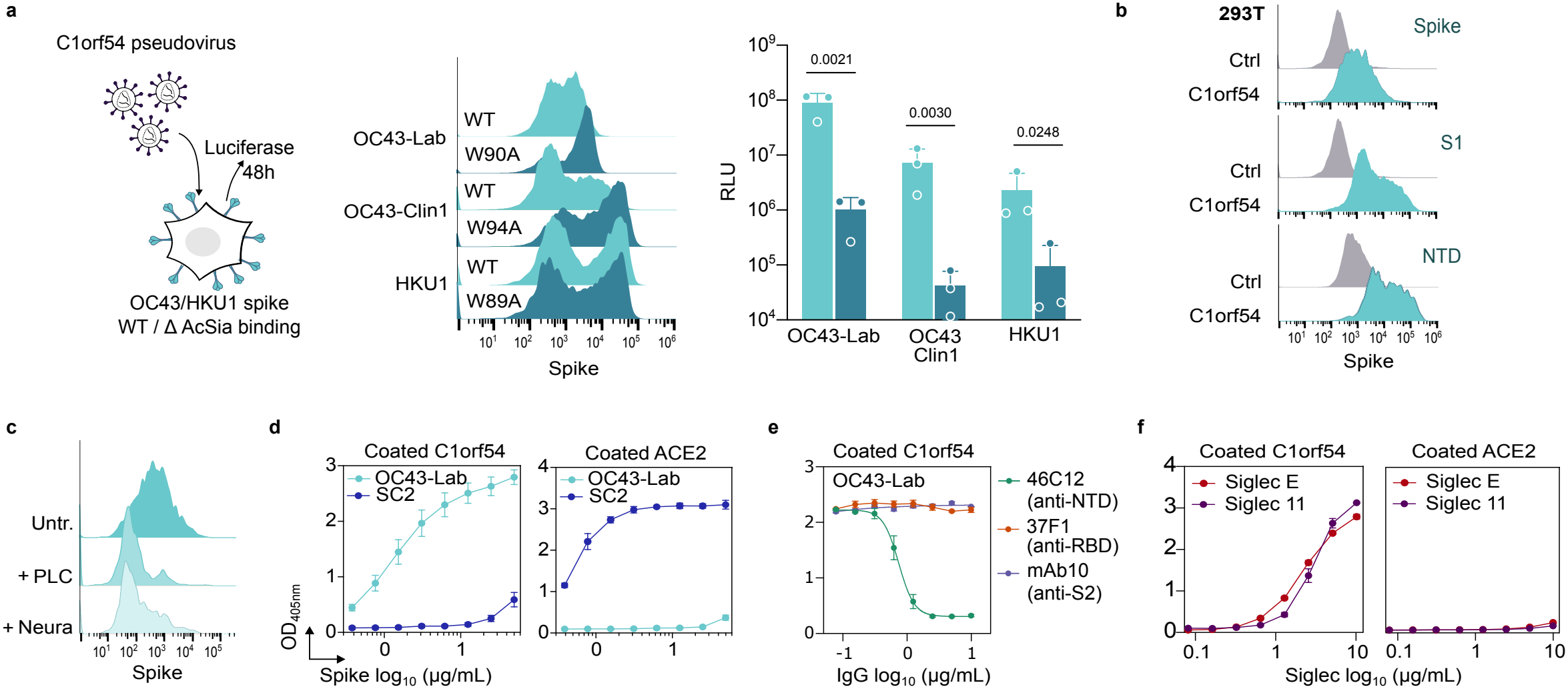
OC43 spike binds C1orf54. **a. Role of the N-ter domain (NTD) of OC43 and HKU1 spikes in the interaction with C1orf54.** Residues in OC43 and HKU1 NTD are necessary for spike binding to sialic acids. The corresponding residues were mutated in OC43-Lab, OC43-Clin1 and HKU1B spikes (W90A, W94A and W89A mutants, respectively). Experimental design of the reverse infection system (left). 293T cells were transfected with indicated plasmids and spike surface expression was assessed by flow cytometry (middle). Transfected cells were infected with luciferase-encoding C1orf54 pseudovirus. Infection was quantified at 48h pi (RLU) (right). **b. Binding of soluble OC43 Spike, S1 and NTD domains to 293T-C1orf54 cells.** 293T-Ctrl or -C1orf54 cells were incubated with OC43-Lab spike, S1 or NTD recombinant proteins (10 μg/mL). Binding was quantified by flow cytometry. **c. Neuraminidase and PLC abrogate OC43 spike binding to C1orf54.** 293T-C1orf54 cells were treated or not with PLC or neuraminidase. OC43-Lab spike binding was assessed by flow cytometry. **d. Binding of OC43 and SARS-CoV-2 spikes on immobilized C1orf54 or ACE2 measured by ELISA. e. Effect of anti-OC43 monoclonal antibodies (mAbs) on the binding of OC43 spike on immobilized C1orf54.** The anti-NTD (46C12), and not anti-RBD (37F1) or S2 (mAb10) mAbs inhibit binding. **f. Binding of Siglec E and Siglec 11 on immobilized C1orf54 or ACE2 measured by ELISA**. **Statistical analysis. a.** Two-sided unpaired t-test on log-transformed data compared to WT spike. Data are representative of n=3 independent experiments (flow cytometry) or are mean ± SD of n=3 independent experiments (infection or ELISA).

We next generated recombinant ectodomains of OC43-Lab spike to investigate their binding to C1orf54 expressing cells (Fig. 3b, Extended Data Fig. 6b). We produced three constructs: the spike ectodomain, S1 subunit and NTD. They all bound more efficiently to 293T-C1orf54 than control cells, as assessed by flow cytometry. C1orf54-mediated spike binding was abrogated when cells were pretreated with neuraminidase or PLC (Fig. 3c, Extended Data Fig. 6c). We produced the recombinant C1orf54 ectodomain, that was recognized by the anti-C1orf54 polyclonal antibody by ELISA (Extended Data Fig. 6d). We then showed by ELISA binding of OC43, but not SARS-CoV-2 spike, to C1orf54 (Fig. 3d). Conversely, SARS-CoV-2, but not OC43 spike, bound recombinant ACE2. This indicates a direct interaction between C1orf54 and OC43 spike. To confirm that this binding was mediated by the NTD, we produced two anti-OC43 monoclonal antibodies (mAbs): 37F1 and 46C12 that bind to the putative RBD and the NTD, respectively ^41^. Both antibodies efficiently bound to OC43-Lab spike by ELISA, and neutralized OC43-Lab infection in M14 target cells (Extended Data Fig. 6e-f). By ELISA, 46C12 abrogated binding of OC43 spike to C1orf54, whereas 37F1 and another S2-targeting mAb (mAb10) were inactive (Fig. 3e). We also observed binding of Siglec E and Siglec 11, another protein that recognizes α-2,8-linked sialic acids, to C1orf54 and not to ACE2 by ELISA (Fig. 3f). Altogether, these results demonstrate a direct binding of the OC43 NTD to the 9-O-actetylated sialic acids of C1orf54.

## Role of C1orf54 in human astrocytes

We then examined the role of C1orf54 in OC43 replication in cells naturally expressing this protein. We first asked whether the anti-C1orf54 pAbs inhibited the OC43 receptor function of the protein. The antibodies reduced OC43-Lab and OC43-Clin1 pseudovirus entry in 293T-C1orf54 cells in a dose-dependent manner, whereas the isotype antibody was inactive (Extended Data Fig. 7a). The anti-C1orf54 antibodies also neutralized infection with authentic OC43-Lab and OC43-Clin2 viruses in HRT18-C1orf54 cells (Fig. 4a). We then examined whether the antibodies inhibited infection of cells naturally expressing C1orf54. The human monocytic cell line THP1 express high levels of C1orf54 RNA ^30^. We confirmed the presence of C1orf54 in THP1 cells by flow cytometry (Fig. 4b, Extended Data Fig. 7b). PLC reduced C1orf54 levels (Fig. 4b). Both PLC and preincubation with anti-C1orf54 antibody inhibited infection by OC43-Lab (Fig. 4b, Extended Data Fig. 7c). We then generated THP1-C1orf54-KO cells by CRISPR-Cas9 single-guide RNA (sgRNA) (Fig. 4c, Extended Data Fig. 7d). The cells became resistant to OC43-Lab infection, whereas cells treated with a control sgRNA (THP1-Ctrl-KO) remained sensitive (Fig. 4c). OC43-Lab efficiently infected parental THP1 and THP1-Ctrl-KO cells differentiated into macrophages but not THP1-C1orf54-KO cells (Fig. 4d, Extended Data Fig 7e-g).

**Figure 4.**
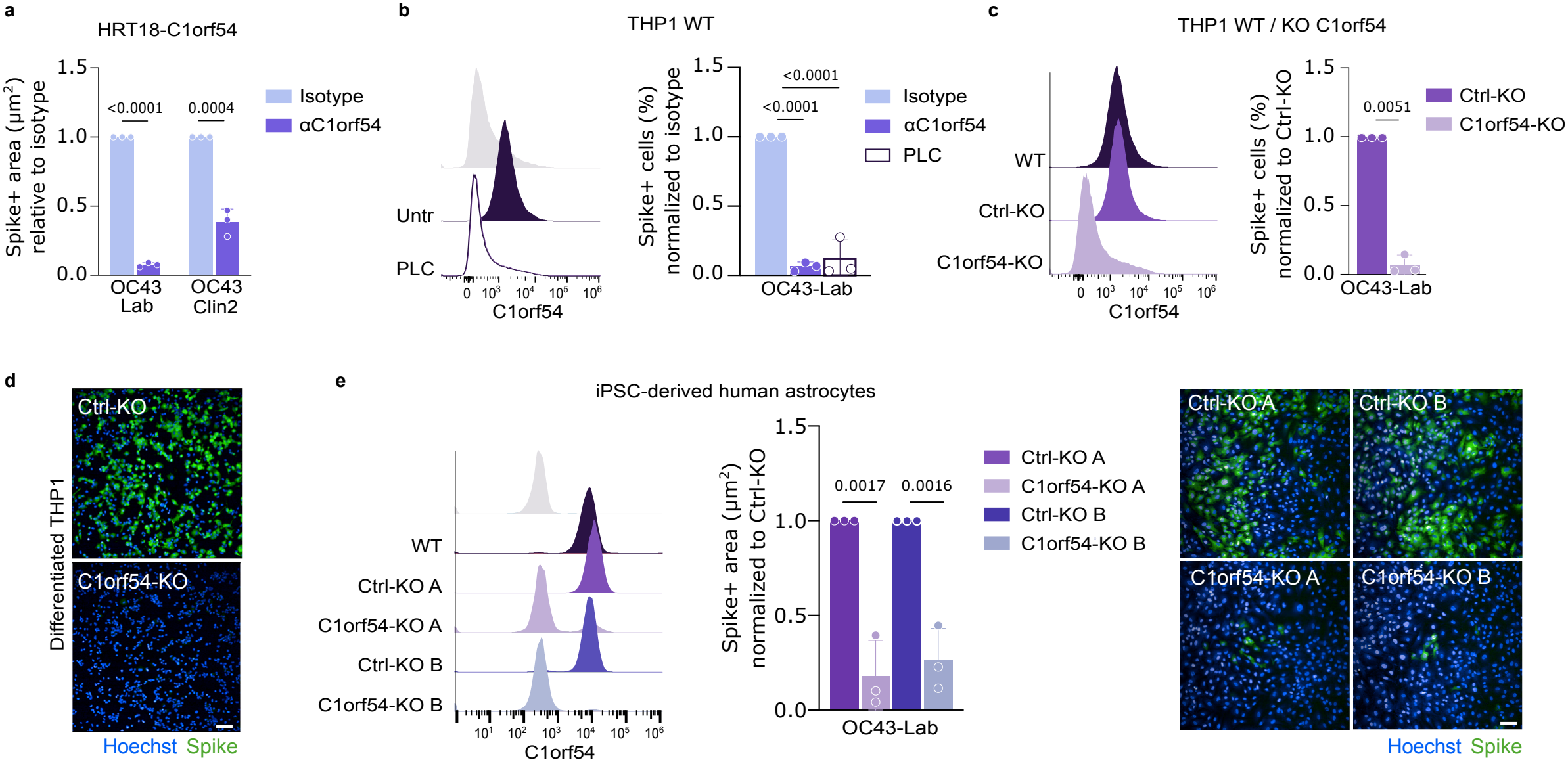
Endogenous C1orf54 is required for OC43 infection. **a. Neutralizing activity of the anti-C1orf54 pAb in HRT18-C1orf54 cells.** HRT18-C1orf54 cells treated with anti-C1orf54 or control isotype pAbs (50 µg/ml) were infected with authentic OC43-Lab or OC43-Clin2 virus. Infection was quantified at 48 h pi (spike+ area). **b. C1orf54 expression and neutralizing activity of anti-C1orf54 pAbs in THP1 cells.** Cells were treated or not with PLC and surface levels of C1orf54 was measured by flow cytometry (left). THP1 cells treated with anti-C1orf54 or control isotype pAbs (0.4 µg/ml) or with PLC were infected with OC43-Lab. Infection was quantified at 48 h pi by flow cytometry (spike+ cells normalized to isotype-treated cells) (right). **c. THP1 C1orf54-KO cells are unsensitive to OC43.** THP1-C1orf54-KO or THP1-ctrl-KO were generated by CRISPR-Cas9 targeting and surface levels of C1orf54 were measured by flow cytometry (left). Cells were infected with authentic OC43-Lab. Infection was quantified at 48 h pi by flow cytometry (spike+ cells normalized to Ctrl-KO cells) (right). **d. OC43 infection in THP1 differentiated macrophages.** THP1-C1orf54-KO or THP1-Ctrl-KO were differentiated into macrophages and infected with authentic OC43-Lab. Infection was quantified at 48 h pi by IF. A representative image is shown. **e. Role of C1orf54 in human iPSC-derived astrocytes.** Two independent C1orf54 and Ctrl KO cells (termed KO A and KO B) were generated in iPSC-derived astrocytes by CRISPR-Cas9 targeting. C1orf54 levels w measured by flow cytometry (left). Cells were infected with authentic OC43-Lab. Infection was quantified at 20 h pi by IF (spike+ cells normalized to Ctrl-KO cells) (middle). Representative images are shown (right). **Statistical analysis. a.** Two-sided unpaired t-test compared to isotype. **b.** One-way ANOVA with Dunnett’s multiple comparisons compared to isotype. **c-e.** Two-sided unpaired t-test compared to Ctrl-KO cells. Data are representative of n=3 independent experiments (flow cytometry) or are mean ± SD of n=3 independent experiments (infection). Scale bar: 100 μm.

OC43 causes rare encephalitis in humans ^42^ ^43^ and infects human astrocytes and other brain cells in culture ^44^ ^45^. Human astrocytes express C1orf54 RNA ^30^. We detected the protein in primary human iPSC-derived astrocytes by flow cytometry (Fig. 4e). We generated two independent C1orf54 KO astrocyte populations (termed KO A and KO B) (Fig. 4e, Extended Data Fig. 7j,k)). OC43-Lab infection was significantly decreased in the KO populations relative to Ctrl cells. C1orf54 depletion did not impair infection by the unrelated Modified Vaccinia Ankara virus (MVA-GFP) (Extended Data Fig. 7j,k). Therefore, endogenous levels of C1orf54 in human astrocytes support efficient OC43 replication.

## C1orf54 is an embecovirus binding receptor

OC43 originated from BCoV through zoonotic transmission ^46^ and is genetically close to other animal embecoviruses ^8^ ^9^ ^10^. We assessed the capacity of C1orf54 from selected mammals (bovine, mouse, horse, and hamster) to induce OC43 infection. The C1orf54 protein displays variability among these species, but residues T40 and T51 potentially involved in glycosylation and D106 in GPI-anchoring are conserved (Extended Data Fig. 8a). Animal proteins were correctly expressed at the cell surface upon transient transfection and supported OC43-Clin1 pseudovirus entry (Fig. 5a,b, Extended Data Fig. 8b). This suggests that C1orf54 homologs may contribute to infection of OC43 and close viruses.

**Figure 5.**
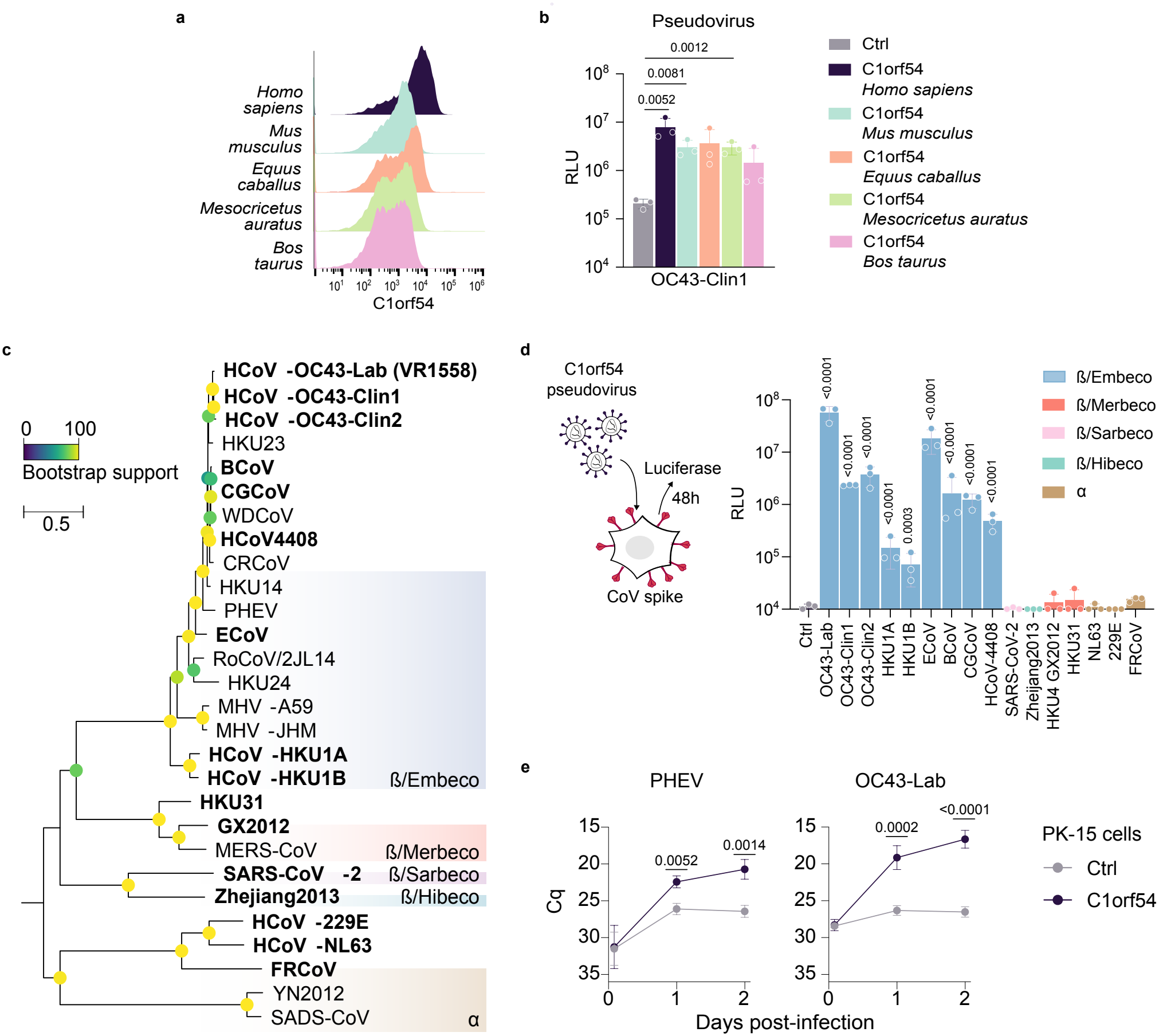
C1orf54 is a broad binding receptor for embecoviruses. **a. Surface expression of human and animal C1orf54.** The proteins from indicated species were transfected in 293T cells and surface levels were measured by flow cytometry with anti-C1orf54 pAb. **b. C1orf54 from different species mediate OC43-Clin1 pseudovirus entry.** Infection was quantified by measuring luciferase activity (RLU) at 48h pi. **c. Phylogenetic tree of OC43, β- and α-coronaviruses based on the spike gene.** Spikes used in functional studies are in bold. **d. Embecovirus spikes allow C1orf54 pseudovirus infection.** Experimental design of the reverse infection system (left). 293T cells were transfected with indicated spike plasmids. Cells were infected with luciferase-encoding C1orf54 pseudovirus. Infection was quantified at 48h pi (RLU) (right). **e. C1orf54 enhances porcine hemagglutinating encephalomyelitis virus (PHEV) infection.** PK-15 pig cells were transduced to express C1orf54 and infected with PHEV or OC43-Lab. Infection was measured by the levels of viral RNA in the supernatants at the indicated time points. **Statistical analysis. b-d.** One-way ANOVA on log-transformed data with Dunnett’s multiple comparisons compared to Ctrl. **e.** Two-way ANOVA with Šidák’s multiple comparison test compared to Ctrl. Data are representative of n=3 independent experiments (flow cytometry) or are mean ± SD of n=3 independent experiments (infection).

We next documented the role of C1orf54 on the entry of other embecoviruses. We tested the ability of C1orf54 pseudovirus to infect cells expressing a panel of spikes from 9 embecovirus and 7 other coronaviruses using the reverse system introduced above. The spikes were selected based on a spike-gene phylogeny of α- and β-coronaviruses and were all expressed at the cell surface (Fig. 5c, Extended Data Fig. 8c). The embecovirus spikes (OC43-Lab, OC43-Clin1, OC43-Clin2, HKU1A, HKU1B, ECoV, BCoV, CGCoV and HCoV-4408) triggered C1orf54 pseudovirus entry, whereas the other spikes were inactive (Fig. 5d). We then confirmed the ability of embecoviruses spikes to trigger cell-cell fusion in C1orf54+ cells and extended this observation to other embecoviruses: HKU23, HKU24 and PHEV (Extended Data Fig. 8d). The only exception was Murine Hepatitis Virus (MHV-A59 and MHV-JHM strains), that were not sensitive to C1orf54. As a control, we included fusogens from other viral species (MERS, Nipah, Measles, HERV-W). Their fusion was not enhanced by C1orf54 (Extended Data Fig. 8d). To further explore the role of C1orf54 with an infectious animal embecovirus, we generated PK-15 pig cells overexpressing this protein (Extended Data Fig. 8e). C1orf54 increased replication of PHEV and OC43-Lab in these cells (Fig. 5e). Therefore, C1orf54 supports fusion or entry mediated by all tested embecovirus spikes, with the notable exception of MHV, which engages CEACAM1 as a binding receptor through its NTD^47^ ^48^.

## Discussion

Here, we demonstrate that C1orf54 is a binding receptor mediating entry of OC43. Spike binding required both the NTD sialoglycan-binding groove (abrogated by the W90A/W94A substitutions) and the 9-O-acetylated sialic acids of C1orf54. Several features of C1orf54 are of interest. First, it challenges the classical distinction between glycolipid attachment factors and protein receptors. Among the few other sialylated membrane proteins tested, only C1orf54 supported OC43 entry, suggesting selectivity rather than a generic property of sialylated membrane proteins. It will be however worth determining whether other 9-O-acetylated sialylated proteins may trigger OC43 entry, even if they are rare in mammals. Our findings thus reshape current models of embecovirus attachment. Rather than docking onto generic sialoglycans, embecoviruses appear to recognize specific host sialoproteins presenting 9-O-acetylated, preferentially α2,8-linked disialic acid in a permissive protein context ^49^.Second, the breadth of activity of C1orf54 is remarkable: C1orf54 supported to various extents fusion or entry of most of embecovirus spikes tested, including OC43, HKU1, ECoV, BCoV, PHEV and others, justifying our designation of C1orf54 as a broad binding receptor for embecoviruses.

With OC43, C1orf54 boosted entry more for clinical isolates (about 800-fold) than for the lab-adapted strain (about 40-fold). The latter has been passaged many times since its isolation in 1967 and has acquired altered entry pathways and tropism compared to primary isolates ^24^ ^5^. OC43-Lab replicates in most of human cell lines, irrespectively of C1orf54 expression, suggesting that additional receptors are involved. Beyond C1orf54, proteinaceous receptors engaged by the RBD have been identified for HKU1 and PHEV. That anti-RBD mAbs neutralize OC43 infectivity supports the role of the RBD in receptor binding, and thus the existence of a proteinaceous receptor ^41^. Future work will thus help determining whether clinical OC43 uses a second receptor after binding to C1orf54. Use of primary isolates (OC43-Clin1 and the mNG-expressing OC43-Clin2), combined with the design of an original and robust culture system based on HRT18-C1orf54 cells will allow studying further cellular requirements for viral entry and replication.

We established receptor activity in cell lines expressing or overexpressing C1orf54 and in human iPSC-derived astrocytes that naturally express the protein. This offers a plausible basis for the neurotropism of OC43 ^42–45^. The RNA expression pattern of C1orf54 in lung, brain and myeloid cells ^30^ warrants further functional studies. While we were completing our work, a preprint reported a similar role for C1orf54 in OC43 spike binding and viral entry in hBECs ^50^. Our results are in line with this report, as they suggest that endogenous C1orf54 supports OC43 replication in several relevant target cell types.

Our study has limitations. The exact 9-O-acetylated O-glycan(s) carried by C1orf54 remain undefined. Candidate glycosylation sites (T40, T51) were probed indirectly by mutagenesis. Structural and glycoproteomic definition of the interaction by cryo-EM and mass-spectrometric mapping of its O-glycans will establish whether protein contacts complement the sialoglycan determinant and why other sialylated proteins fail to substitute. Without affinity measurements or a structure of the complex, we cannot yet distinguish a *bona fide* receptor from a high-avidity attachment factor acting upstream of another fusion trigger.

The identification of C1orf54 as a broad binding receptor for embecoviruses provides a molecular tool to dissect the tropism, pathogenicity and cross-species transmission of this widespread group of coronaviruses, as well as a rational basis to anticipate and perhaps counteract the emergence of next zoonotic embecoviruses.

## Data availability

Raw sequence data (human reads removed) for the OC43 viruses were deposited in the European Nucleotide Archive (ENA) portal (https://www.ebi.ac.uk/ena/) under bioproject accession number PRJEB131965. The raw data of the main figures are available within the supplementary information. The raw data of the extended data are available from the corresponding author upon reasonable request.

Supplementary Information is available for this paper.

## Author contributions

Experimental strategy design: AW, MCS, JP, CPB, DP, IF, JD, RS, OS

Data acquisition and analysis: AW, MCS, JP, CPB, DP, IS, LV, CP, IM, ET, FGB, ADC, MLB, FP, JB, IM, JC, FP, CC, IAM, IF, JD

Vital materials and expertise: AW, JP, DV, GM, CB, BST, AS, MP, MD, AP, LVDH, ESL, VT, TH

Manuscript writing: AW, OS

Manuscript editing: AW, MCS, CPB, DP, TB, NC, JB, IF, JD, RS, OS All authors read and approved the final version of the manuscript.

## Acknowledgments

We thank Felix Rey and Chiara Zurzolo for discussion and critical reading of the manuscript, Nathalie Aulner, Nassim Mahtal and the UtechS Photonic BioImaging (UPBI) core facility (Institut Pasteur), Pierre Charneau for help in lentiviral pseudotype preparation, Minxing Zhang for additional suggestions and experiments, Ronald Dijkman for providing a clinical OC43 strain. OS lab is funded by Institut Pasteur, the HERA projects DURABLE (grant 101102733), European Vaccine Hub (EVH), LEAPS (grant 101094685), ANRS-MIE (D25266 IMMUNO-COVID), Labex IBEID (ANR-10-LABX-62-IBEID), the ANR (ANR-25-CE15-1885 VIROBAR), the Vaccine Research Institute (ANR-10-LABX-77), the PEPR-MIE SURVI3, the INSERM Impact Santé program of France 2030 (AIR-MT). ESL lab is funded by the INCEPTION program (Investissements d’Avenir grant ANR-16-CONV-0005), the NIH PICREID program (Award Number U01AI151758), the HERA European program DURABLE (101102733) and the Labex IBEID (ANR-10-LABX-62-IBEID). HM laboratory is funded by the Institut Pasteur, the Milieu Intérieur Program (ANR-10-LABX-69-01), REACTing, and EU (RECOVER) grants. IF laboratory is funded by the French ANR (Agence Nationale de la Recherche), grants ANR-13-ISV8-0002-01, ANR-10-LABX-62-10 IBEID, Wellcome Trust collaborative grant (UNS22082), ANRS-MIE (grant AAP2025 ANRS0731) as well as by Institut Pasteur. Work in UPBI is funded by grant ANR-10-INSB-04-01 and Région Ile-de-France program DIM1-Health. AP laboratory is supported by ANRS00864-R-PR, NeuDevCOVID-Emergencies LMIC, CFP 2024. RS is supported by an ERC Advanced Grant (101019724, EVADER) and a grant from the Spanish Ministry of Research, Innovation and Universities (PID2024-158548NB-I00, ES-DiVER). JD is supported by a Marie Skłodowska-Curie Actions Postdoctoral Fellowship (101104880, EmerVir) and a Ramón y Cajal contract from the Spanish Ministry of Research, Innovation and Universities (RYC2024-050335-I).

The funders of this study had no role in study design, data collection, analysis and interpretation, or writing of the article.

## Competing interest Statement

The authors declare no conflict of interest.

## Materials & Methods Plasmids

### Spikes

Codon-optimized OC43-VR1558 (OC43-Lab) (RefSeq: YP_009555241.1), OC43-259 (OC43-Clin1) and OC43-mNG (OC43-Clin2) spikes were ordered as synthetic genes (GeneArt, Thermo Fisher Scientific) into a pCDNA3.1 backbone. A C-terminal 17-residue cytoplasmic-tail truncation was performed to enhance surface expression, using the Q5 Site-Directed Mutagenesis (SDM) Kit (New England Biolabs). phCMV-HKU1A (RefSeq: <u>YP_173238.1</u>), phCMV-HKU1B/C (UniProtKB/Swiss-Prot: <u>Q0ZME7.1</u>) SARS-CoV-2 (BA4/5), HKU4GX2012, NL63, 229E were previously described ^51^ ^7,52^. Codon optimized CGCoV (Genbank: ABP38313.1), HCoV-4408 (Genbank: ACT11030.1), BCoV (Genbank: NP_150077.1) and HKU23 (Genbank: QEY10641.1) spikes were ordered as synthetic genes (Genescript) into a pCAGGs backbone. Expression plasmids from ECoV, Zeijang 2013, HKU31, FRCoV, HKU24, PHEV, MHVA59, MHVJHM, MERSCoV, SADS, Yn2012, Nipah,

Measles, HERVW were described ^53,54^. W89A HKU1 B Spike was previously described ^55^. OC43-Lab W90A and OC43-Clin1 W94A were generated by SDM. pQCXIP-Empty control (referred as Ctrl), pQCXIP-BSR-GFP11 and pQCXIP-GFP1-10, pCSDest-TMPRSS2 and pcDNA3.1-hACE2 were previously described ^35^.

### C1orf54

*Homo sapiens* C1orf54 (RefSeq: NP_001287969.1) wt and mutant proteins and animal proteins were ordered as codon-optimized gene clones into pcDNA3.1 (GeneArt, Thermo Fisher Scientific). For C1orf54-ΔGPI, the 106-131 domain was removed. For C1orf54-Thy1, aa 106-131 were replaced by a linker (QLENGGI) followed by Thy1 GPI (SLLVQNTSWMLLLLLSLSLLQALDFISL). For C1orf54-ACE2, aa 106-131 were replaced with a linker (GSAGSAAGSGEF) followed by the transmembrane and cytoplasmic sequence of human ACE2: (SIWLIVFGVVMGVIVVGIVILIFTGIRDRKKKNKARSGENPYASIDISKGENNPGFQNTDDVQTSF). Glycosylation mutants were generated by SDM (New England Biolabs). Animal C1orf54 were from *Bos Taurus* (RefSeq: NP_001069814.1); *Equus Caballus* (RefSeq: XP_023497036.1); *Mesocricetus Auratus* (RefSeq: XP_021091126.1) *Mus Musculus* (RefSeq: NP_705733.2). pLV-C1orf54 was generated by gateway cloning.

### Others

Expression plasmids coding wt and catalytically inactive HE mutants were previously described^35^. Expression plasmids coding for NRP2, CEACAM6, NCAM1, MUC1, MUCL1 and CD24 were from Sinobiological (respectively HG10695-CF, HG10823-UT, HG10673-CM, HG12123-CM, HG15716-CM, HG11030-UT).

All plasmids were sequenced before usage.

## Cells

293T, HRT18 cells were from the American Type Culture Collection (ATCC) and cultured in Dulbecco’s Modified Eagle’s Medium (DMEM) with 10% fetal bovine serum (FBS) and 1% penicillin/streptomycin (PS). M14 cells were from ATCC and cultured in Roswell Park Memorial Institute (RPMI) medium with 10% FBS and 1% PS. THP1 cells were from ATCC and cultured in RPMI-1640 with 10% FBS, 1% PS, 2 mM L-glutamine. 293T GFP-split cells were previously described ^56^ and cultured with puromycin (1 µg/mL, InvivoGen). 293T and HRT18 cells stably expressing C1orf54 were generated by transduction with lentiviral particles as previously described ^56^ and were cultured with puromycin (1 µg/mL for 293T cells and 5 µg/mL for HRT18 cells). Cells were routinely screened negative for mycoplasma. Cells were authenticated by genotyping (Eurofins).

## Reagents

Neuraminidase (Sialidase from *Arthrobacter ureafaciens*) was from Roche (10269611001), Phospholipase C (PLC) was from Invitrogen (10615763).

## Viral strains

OC43-Lab (VR-1558) was from ATCC (https://www.atcc.org/products/vr-1558). HKU1A (HCoV-HKU1/NDL/IPP01/2022, accession number OR260091) was described ^7^. SARS-CoV-2 KP.3.1.1 (hCoV-19/France/BRE-RELAB-IPP06405/2024, GISAID ID: EPI_ISL_19205879) was described ^35^. PHEV (strain 67N) was obtained from the National veterinary Services Laboratories (NVSL, USDA) and amplified in swine kidney primary cells (SPKC) as previously described ^53^. MVA was previously described ^57^.

## Sequence alignments

Alignments of OC43 spikes and animal C1orf54 were performed using Protein Blast with default settings (NCBI).

## OC43-Clin1 virus

### Origin of the sample

Respiratory material was obtained in the winter of 2022-2023 at Amsterdam UMC. Material was collected in Universal Transport Medium (Copan) and stored at -80°C. Details on the disease of the patient are unknown as materials were donated for research anonymously. The presence of HCoV-OC43 was determined via real time qPCR.

### OC43-Clin1 isolation and culture on Human bronchiolar epithelium

SmallAir^TM^, reconstructed human bronchiolar epithelium cultures differentiated for 4 weeks were from Epithelix (Saint-Julien-en-Genevois, France) and cultured in 700 μL SmallAir^TM^ media on the basal side of the air/liquid interface (ALI) cultures and monitored for healthy cilia movements. Cultures were kept at 33 °C with 5% CO_2_. One hour before infection, mucus was removed from the apical side by washing with HBSS (Gibco). For viral isolation, cells were infected with nasal swabs diluted at a 1:4 ratio in universal transport medium (Copan) for 2 h at 33°C. Viral input was removed and cells were washed three times with 200 μL of HBSS (Gibco). Apical side was harvested at days 4 and 5 pi by adding 200 μL HBSS for 10 min at 33°C and collecting the liquid on the apical side and diluting it (1:1) in virus transport medium. The harvest was centrifuged at 1000 g for 5 min to remove debris, 50 µL was used for qPCR and remaining samples were stored at -80°C.

### Sequencing of OC43 strains

RNA was extracted from supernatants using the QIAamp Viral RNA kit (Qiagen). Extracted RNA was treated with Turbo DNase (Ambion) followed by ribosomal RNA ^58^. RNA was reverse-transcribed into double stranded cDNA using random hexamers, and libraries prepared using the Nextera XT kit (Illumina), before sequencing on an Illumina NextSeq500 (2 × 75 cycles). Raw sequence data (human reads removed) will be deposited in the Sequence Read Archive (SRA, https://www.ncbi.nlm.nih.gov/sra) under BioProject accession numbers PRJEB131965.

### Genome assembly

Adapters and low-quality sequences of raw reads were removed using Trimmomatic v0.39 ^59^. The trimmed reads were assembled using megahit v1.2.9 ^60^ with default parameters. The contigs were queried against the NCBI non-redundant protein database using DIAMOND v2.0.4 ^61^, to identify potential contaminants in addition to the OC43 genome. Next, trimmed reads were mapped onto the assembled scaffold using bwa v0.7.18 ^60^. The mapping data was visually checked to confirm the accuracy of the obtained genome using Geneious Prime v2026.1.4. The sequence of the isolated viruses was deposited in GenBank, ID: HCoV-OC43/xxxxxx, accession numbers XXXX (pending).

## Generation of OC43-Clin2 strain

Low passage HCoV-OC43-500 was kindly provided by Ronald Dijkman^25^. Detailed description of the reverse genetics platform and phenotyping of the rHCoV-OC43-500 mNeonGreen (mNG) is in preparation (B. S. Trüeb et al). In brief, viral RNA was reverse transcribed into cDNA and fragments were amplified by PCR. The 14 PCR fragments, 2 synthetic fragments carrying the homology arms to the pCC1BAC-His3 vector and the linearized vector pCC1BAC-His3, which contains the T7 RNA polymerase promoter sequence immediately upstream of the 5′ end of the genome, were simultaneously transformed into yeast (*Saccharomyces cerevisiae* VL6-48N) as described ^62^. Fragment 1 spans genome positions (nt 100–2,809; 2,710 bp), Fg.2 (nt 2,563–5,481; 2,919 bp), Fg.3 (nt 5,277–8,040; 2,764 bp), Fg.4 (nt 7,830–10,757; 2,928 bp), Fg.5 (nt 10,495–13,447; 2,953 bp), Fg.6 (nt 13,245–16,161; 2,917 bp), Fg.7 (nt 15,890–18,714; 2,825 bp), Fg.8 (nt 18,444–21,272; 2,829 bp), Fg.9 (nt 21,064–23,267; 2,204 bp), Fg.10 (nt 22,947–25,894; 2,948 bp), Fg.11A (nt 25,669–27,831; 2,163 bp), Fg.11B (nt 28,496–29,158; 663 bp) and Fg.12 (nt 28,877–31,160; 2,284 bp). mNG was introduced as a fragment (Fg.mNG; nt 27,785–28,541; 757 bp) inserted between Fg.11A and Fg.11B. The mNG reporter gene was inserted in place of the NS5a gene, with deletion of the first 93 bases of NS5a.

The yeast artificial chromosome (YAC) containing viral cDNA was cleaved with NaeI HF which cuts downstream of the 3′ end poly(A) tail and the linearized DNA was used for in vitro transcription using the T7 RiboMAX Large Scale RNA production system with m7G(5′)ppp(5′)G cap provided as described. Additionally, a similar protocol was performed on a PCR product of the *N* gene from HCoV-OC43, producing a capped mRNA that encodes the N protein. Then, 1–10 μg of in vitro transcribed viral RNA was electroporated together with 2 μg of the *N* gene transcript into BHK-MHV-N cells expressing the MHV coronavirus N protein ^63^. Electroporated cells were co-cultured with HRT-18G cells. Progeny virus collected after electroporation was termed passage 0 (P0) and used to produce P1 stocks.

## Phylogenetic and recombination analysis

All available complete OC43 genome sequence data and metadata were retrieved from BV-BRC (PMID: 36350631) (https://www.bv-brc.org/) in November 2026 and subsampled to keep at most 10 genomes per genotypes, spread in time and geographic location. Sequences were aligned using MAFFT v.7.467 ^64^ and the alignment was checked for accuracy using BioEdit v7.2.5. We used a combination of six methods implemented in RDP5 ^65^ (RDP, GENECONV, MaxChi, Bootscan, SisScan, and 3SEQ) to detect potential recombination events in the newly reported genomes. The ModelFinder application ^66^, as implemented in IQ-TREE v 3.1.0 ^67^, was used to select the best-fitting nucleotide substitution model, and maximum-likelihood phylogenies were inferred using complete genomes or the spike coding sequences. Branch support was calculated using ultrafast bootstrap approximation with 1000 replicates ^68^. The phylogenies were visualized using the auspice module from Nextstrain ^69^. Interactive phylogenies are available at: https://github.com/Simon-LoriereLab/OC43.

## Analysis of OC43 replication by RT qPCR

Viral RNA was extracted from culture supernatants using the Quick-DNA/RNA Viral 96 Kit (Zymo) according to manufacturer’s instructions. qPCR was run using the Luna Universal Probe One-Step kit on a QuantStudio6 (Thermo) according to manufacturer’s instructions using the following primers: 5’-ATTCCAGATCTACTTCGCGC-3’ and 5’-GCATCCTTGCCAAGTTTTGC-3’. A DNAString was used for generating a standard curve (5-GTTACTATATTGAAGGCTCAGGAAGGTCTGCTCCTAATTCCAGATCTACTTCGCGCACATCCAGCAGAGCCTCTAGTGCAGGATCGCGTAGTAGAGCCAATTCTGGCAATAGAACCCCTACCTCTGGTGTAACACCTGACATGGCTGATCAAATTGCTAGTCTTGTTCTGGCAAAACTTGGCAAGGATGCCACTAAACCTCAGCAAGTAACTAAGCATACTGCCAAAGAAGTCAG-3’).

## 50*%* tissue culture infectious dose (TCID50) quantification for OC43 isolates

Culture supernatants were thawed and serially diluted (10-fold) from 10^−1^ to 10^−8^ in DMEM. Six replicates of viral dilutions (50 µL each) were seeded in flat bottom 96-well plates and mixed with 1.8 x10^4^ HRT18 cells in DMEM-3% FBS (150 µL). Cells were fixed 6 days pi and living cells were stained with crystal violet. Titers (TCID50) were determined as the lowest viral concentration without positive staining in 50% of the six replicates.

## ORFeome screening

The ORFeome library V8.1 encoding for 14,595 human ORFs pooled into 163 pools of about 90 ORFs was previously described ^26,27^. C1orf54 was identified through a GFP-split fusion assay ^56^. Briefly, 293T cells stably expressing GFP 1-10 were transfected in suspension with Lipofectamine 2000 (Thermo Fisher Scientific) in 96-well plate with 100 ng of each ORF pool. Simultaneously, 293T cells stably expressing GFP1-11 were transfected with ECoV, OC43-Lab or OC43-Clin1 spikes (25 ng adjusted to 100 ng DNA with pQCXIP-Empty). After 24 h, cells were detached in PBS+EDTA, washed, acceptor and donor cells were mixed at 1:1 ratio and seeded at 6 × 10^4^ cells per well in 96 well-plates. Cells were imaged after 24 h. Images covering 90% of the well surface were acquired on an Opera Phenix High-Content Screening System (Revvity). The GFP area was quantified using the Harmony software (Revvity). Plasmid DNA from pools scoring above threshold in the primary screen was transformed into competent XL10-Gold *Escherichia coli* (Agilent). Individual colonies were picked and grown overnight. Each culture (150 µL) was combined into groups of 12, and plasmid DNA was extracted from these secondary pools using a miniprep kit (Macherey-Nagel, 740588 250) and tested in the GFP-split cell–cell fusion assay. Individual plasmids from each positive pool of 12 were then prepared and assayed by the same method to identify the responsible ORF. Plasmids were sequenced using Whole Plasmid sequencing (Eurofins). The resulting sequences were analyzed by BLASTN (NCBI) against the human sequence collection to assign each hit to its corresponding gene.

## GFP-split fusion assay

Cell–cell fusion assays were performed as previously described ^56^. Briefly, 293T cells stably expressing GFP 1-10 were transfected in suspension with Lipofectamine 2000 (Thermo Fisher Scientific) in 96-well plate with C1orf54, TMPRSS2, ACE2 or combinations. Simultaneously, 293T cells stably expressing GFP1-11 were transfected with OC43-Lab, OC43-Clin1, OC43-Clin2, HKU1A or SARS-CoV-2 (BA.4/5) spikes. 25 ng plasmids were adjusted to 100 ng DNA with pQCXIP-Empty. After 24h, cells were detached in PBS+EDTA, washed, mixed at 1:1 ratio and seeded at 6 × 10^4^ cells per well in 96 well-plates. Cells were imaged 24h post co-culture. Images were acquired on an Opera Phenix High-Content Screening System (Revvity). The GFP+ area was quantified using the Harmony software (Revvity).

## Lentiviral pseudovirus

Pseudoviruses were produced by transfection of 293T cells as previously described ^7^. Briefly, cells were co-transfected with plasmids encoding for lentiviral proteins, a luciferase reporter and either pQCXIP-Empty, OC43-Lab, Clin1, HKU1A, SARS-CoV-2 (BA.4/5) Spike, or C1orf54 plasmids. Pseudotyped virions were harvested 2 and 3 days after transfection. Production efficacy was assessed by measuring HIV Gag p24 concentration.

## Pseudovirus infection

Pseudovirus infection (10 ng p24/well) was performed by spinoculation (1,200xG centrifugation during 2 h at 25°C). After 48 h, 140 μL of media was carefully removed and 60 μL of Bright-Glo lysis buffer (ProMega) was added. After 6 min, luminescence was acquired using an EnSpire^TM^ 2300 plate reader (Revvity).

## Authentic virus infection in transiently transfected cell lines

Cells were infected with OC43-Lab, HKU1A or SARS-CoV-2 (KP3.1.1) at a low MOI (0.01 to 0.1), in DMEM 3% FBS 1% P/S and maintained either at 33°C (OC43 and HKU1A), or 37°C (SARS-CoV-2). Cells were fixed 2 days pi in 4% PFA for 20 min and stained with pan coronavirus spike antibody mAb10 at 1 μg/ml in PBS/BSA/Azide/0.05% Saponin for 1 h at RT followed by anti-human Alexa Fluor 488-conjugated Goat anti-Human Antibody (Thermo Fisher Scientific, 1:500) for 30 min at RT and then by Hoechst at 1:10.000 for 10 min. Images were acquired on an Opera Phenix High-Content Screening System (Revvity). The Spike+ area and number of nuclei were quantified using the Harmony software (Revvity).

## Authentic virus infection in HRT18-Ctrl and HRT18-C1orf54 cell lines

HRT18 cells were seeded in a 96 well plate at 2 x 10^4^ cells/well. Cells were infected with the indicated serial dilutions of OC43 strains. For OC43-Lab and OC43-Clin1, cells were fixed 2 days pi in 4% PFA for 20 min and stained at RT with mAb10 (1 μg/ml) in PBS/BSA/Azide/0.05% Saponin for 1 h followed by anti-human Alexa Fluor 488-conjugated Goat anti-Human Antibody (Thermo Fisher Scientific, 1:500) for 30 min and then by Hoechst at 1:10.000 for 10 min. For OC43-Clin2, the GFP signal was measured. Images were acquired and analyzed as described above.

## Immunofluorescence staining

293T and HRT18 cell derivatives were seeded in 96 well plates at 2 x 10^4^ cells/well. Cells were placed 24h at 37°C and fixed with 4% PFA for 20 min. Cells were stained with anti-C1orf54 polyclonal antibodies (pAbs) (ProteinTech, 30247-1-AP) at 1 μg/ml for 45 min at RT in PBS 1% BSA 0.01% NaAz, followed by staining with Alexa Fluor 488-conjugated Goat anti-Rabbit Antibody (Thermo Fisher Scientific, 1:500), and Hoechst at 1:10.000 for 10 min. Images were acquired as described above.

## Flow cytometry

The following antibodies were used: C1orf54: anti-C1orf54 pAbs (ProteinTech, 30247-1-AP) or control isotype (ProteinTech, 30000-0-AP); TMPRSS2: VHH A01-Fc ^7^; ACE2: VHH B07-Fc ^70^; CEACAM6: 12-0667-42 (Thermo Fisher Scientific); NRP2: anti-Flag (F1804, Thermo Fisher Scientific); NCAM1, MUC1 and MUCL1: anti-myc (MA1-980, Invitrogen); OC43 HE: human polyclonal serum; GFAP: ab4674 (ABCAM). The secondary antibodies were from Thermo Fisher Scientific. Cells were analyzed using an Attune Nxt Flow Cytometer (Life Technologies) with FlowJo 10.10.0 software.

## Sialic acid staining

Cells were seeded at 2x10^5^ cells/well in 24 well plates and treated for 24h with 50 mU/ml neuraminidase or 100 mU/ml PLC. Cells were harvested using Trypsin/0.1% EDTA, washed in PBS and stained 1 h at 4 °C in PBS/1% SVF containing 2.5 µg/ml recombinant mouse Siglec-E-huFc (BioLegend, 551504). Cells were further incubated with Alexa Fluor 647-conjugated Goat anti-Human Antibody (Thermo Fisher Scientific, A-21445, 1:500) for 30 min at 4 °C before fixation in 4% PFA. Data were acquired by flow cytometry as described above.

## Effect of neuraminidase or PLC on pseudovirus infection

293T-C1orf54 cells were plated at 2×10^4^ cells per well in 96-well plates, incubated 24 h at 37°C with 50 mU/ml neuraminidase or with 100 mU/ml PLC. Pseudovirus infection was performed as described above.

## HE enzymatic activity

293T cells were transfected using Lipofectamine 2000 (ThermoFisher), with 10 ng of OC43 HE-wt or -mut, and 25 ng C1orf54, adjusted to 100 ng DNA with pQCXIP-Empty. 24 h post-transfection, HE was measured as described ^35^.

## Recombinant protein production

### Construct design

The sequences encoding the Spike ectodomain of the OC43-Lab strain (S_VR1558), its S1 subunit fused to a human Fc-fragment (S1-Fc), its NTD fused to a human Fc (NTD-Fc), soluble C1orf54 and SARS-CoV-2 BA4/5 Spike were codon-optimized for expression in mammalian cells, synthesized and cloned into expression vectors by Genscript.

The S_VR1558 construct (Genbank AAT84362.1, residues 15-1263) was designed with a CD5 signal peptide (MPMGSLQPLATLYLLGMLVASVL), followed by the sequence of the ectodomain fused to a GCN4 trimerization motif (LIKRMKQIEDKIEEIESKQKKIENEIARIKKIK), a GGRSG linker, an 8xHis-tag and an Avi-tag (GLNDIFEAQKIEWHE), and it was cloned in the pCAGGs vector. To stabilize the protein, the furin site (residues 754-757, RRSR) was mutated to GGSG.

S1-Fc_VR1558 was designed with the signal peptide of IgK (METDTLLLWVLLLWVPGSTG), downstream of a Kozak sequence, followed by residues the Spike residues 14-753 (S1), a thrombin site (LVPRGS), a linker (GGGGDP), and the sequence coding for a human Fc. In The same strategy was followed for NTD-Fc_VR1558 (in this case, comprising the Spike residues 14-306). Both constructs were cloned in pCAGGs.

The construct encoding soluble C1orf54 consists of a Kozak sequence, the IgK signal peptide, C1orf54 (Genbank: BAB15579.1) residues 17-102, a GS linker, a thrombin site, an SA linker, a double-strep tag, a GTG linker, and a Avi-tag, cloned into the pCAGGs plasmid.

The SARS-CoV-2 Spike ectodomain encompasses residues 1-1235 of the BA4/5 variant (Genbank: UPP14409.1), a GSG linker, a Foldon trimerization motif (YIPEAPRDGQAYVRKDGEWVLLSTFL), fused to His-, Strep- and Avi-tags. The construct was cloned in the pCI-Neo plasmid. The prefusion conformation of the ectodomain was stabilized by exchanging the furin site (^677^RRAR^6v80^) to GSAG and mutating six S2 residues into proline (F812P, A887P, A894P, A937P, K981P, V982P).

### Protein expression and purification

Recombinant proteins were expressed in Expi293F^TM^ cells (Thermo-Fischer). The cells were transiently transfected with the plasmids encoding the proteins using FectoPRO^®^ DNA transfection reagent (Polyplus), according to the manufacturer’s instructions. The cells were incubated at 37 °C for 5 days after which the cultures were centrifuged. The proteins were purified from the supernatants by affinity chromatography using a HisTrap Excel column (Cytiva; S_VR1558 and SARS-CoV-2 BA4/5 Spike), a HiTrap Protein G column (Cytiva; S1-Fc_VR1558 and NTD-Fc_VR1558) or a Streptactin column (IBA; soluble C1orf54). The eluted fractions were concentrated and purified by size-exclusion chromatography (SEC) using a Superdex 200 10/300 increase column (Cityva) or a Superose 6 10/300 increase column, which were equilibrated in 10 mM Tris, 100 mM NaCl, pH 8.0. The main peaks corresponding to the proteins of interest were concentrated and stored at −80 °C until further use. Production of ACE2 was previously described ^71^.

## OC43-Lab Spike, S1 and NTD binding to cells

Binding was assessed on live cell by incubating recombinant proteins at 10 μg/ml for 1h at 4°C in PBS 1% BSA 0.01% NaAz, followed by staining with Anti-His Alexa Fluor 647-conjugated Antibody (IC0501R, R&D Systems, 1:600) for Spike, and Alexa Fluor 647-conjugated Goat anti-Human Antibody (Thermo Fisher Scientific, 1:500) for S1-Fc and NTD-Fc. The cells were analyzed by flow cytometry as described above.

## Anti-OC43 human monoclonal antibodies (mAbs)

Synthetic genes encoding the heavy- and light-chain variable regions of the human anti-OC43 spike antibodies 46C12 and 37F1 ^41^ were cloned into expression vectors containing human IgG1 heavy-chain and κ light-chain constant regions, respectively, as previously described ^72^. Recombinant IgG1 antibodies 46C12, 37F1, and Cv2.9116 (referred as mAb10) ^71^ were produced by transient transfection of FreeStyle™ 293-F cells (Thermo Fisher Scientific) and purified as previously described ^72^.

## ELISA

For ELISA analysis of OC43-Lab and SARS-CoV-2 (BA.4/5) spike binding to C1orf54 and ACE2, high-binding 96-well plates (Costar, Corning) were coated overnight with purified recombinant C1orf54 or ACE2 (250 ng/well). Plates were washed with PBS containing 0.05% Tween 20 (PBST), blocked for 2 h with 2% BSA and 1 mM EDTA in PBST (blocking buffer), washed again, and incubated with soluble 8×His-tagged spike proteins at an initial concentration of 50 µg/ml followed by 7 successive 2-fold dilutions in PBS. After washing, plates were incubated for 1 h with HRP-conjugated rabbit anti-6×His-tag antibody (Abcam, 1 µg/ml) in blocking buffer. Plates were washed and developed with 100 µl/well of ABTS substrate solution (Euromedex).

For competition ELISAs, plates were coated with purified recombinant C1orf54 (250 ng/well), blocked, washed, and incubated for 2 h with soluble OC43-Lab spike protein (2 µg/ml) and serial 2-fold dilutions of competing antibodies in PBS (0.08–10 µg/ml). Bound spike protein was detected with HRP-conjugated rabbit anti-6×His-tag antibody as described above.

To detect sialic acids, plates were coated overnight with purified C1orf54 or ACE2 ectodomain (250 ng/well). After washing and blocking for 2 h, plates were incubated with Fc-tagged Siglec-E (BioLegend, 551504) or Siglec-11 (R&D Systems, 3258-SL-050) proteins at an initial concentration of 10 µg/ml followed by 7 successive 2-fold dilutions in PBS. Bound proteins were detected with HRP-conjugated goat anti-human IgG antibody (Jackson ImmunoResearch; 1 µg/ml) as described above.

To assess binding of the 37F1 and 46C12 IgG1 antibodies to HCoV spike proteins, plates were coated with purified soluble spike proteins (250 ng/well), blocked, washed, and incubated for 2 h with antibodies at an initial concentration of 10 µg/ml followed by 7 successive 4-fold dilutions in PBS. Bound antibodies were detected with HRP-conjugated goat anti-human IgG antibody as described above. Cv2.9116 (mAb10 ^71^) was included as a positive control. Absorbance was measured at 405 nm, and background values from coated wells incubated with PBS alone were subtracted. Plates were washed using a HydroSpeed microplate washer and read using a Sunrise microplate absorbance reader (Tecan).

## Neutralization assays

### OC43 neutralization with 46C12 and 37F1

M14 cells were plated at 2×10^4^ cells per well in a μClear 96-well plate (Greiner Bio-One). OC43-Lab strain was incubated with serially diluted 46C12 or 37F1 for 30 min at RT and added to the cells. 48 h pi, cells were fixed with 4% PFA, stained and analyzed by IF as described above. The percentage of neutralization was calculated using the area of Spike as the value with the following formula: 100 × (1 − (value with mAbs − value in ‘noninfected’)/(value in ‘no mAbs − value in ‘noninfected’)). Neutralizing activity of each mAb was expressed as IC50. IC50 values were calculated using a reconstructed curve with the percentage of neutralization at the different indicated concentrations.

### OC43-Clin1 pseudovirus neutralization with anti-C1orf54 pAb

293T-C1orf54 cells were plated at 2×10^4^ cells per well in a white plate (Greiner Bio-One). After 24 h, cells were incubated 30 min with serially diluted anti-C1orf54 or control isotype pAb. Infection was performed and measured as described above.

### OC43-Lab and Clin-2 neutralization with anti-C1orf54 pAb

HRT18 cells were plated at 2×10^4^ cells per well in a μClear 96-well plate. After 24 h, cells were incubated 30 min with anti-C1orf54 or control isotype pAb (50 μg/ml). OC43-Lab or OC43-Clin2 (at a low MOI) were then added to the cells. At 48 h pi, cells were stained and analyzed by IF as described above.

THP-1 cells were plated at 1 × 10^5^ cells per well in 96-well U-bottom plates and incubated for 30 min with anti-C1orf54 or control isotype pAb (0.4 μg/ml). OC43-Lab (at a low MOI) was added to the cells. At 48 h pi, cells were stained with mAb10-AF488 and analyzed by flow cytometry as described above.

## Differentiation and infection of THP1 cells

To differentiate THP1 cells in macrophages, 5 × 10^4^ cells/well were seeded in 96-well plates in RPMI medium supplemented with Phorbol Myristate Acetate (PMA, at 100 nmol). After 48 h, differentiation was assessed by staining cells with anti-CD14 FITC, anti-CD11b PerCP-Cy5.5 (Biolegend, 301328), and Anti-36 BV605 (BD, 563518) and flow cytometry analysis. For infections, OC43-Lab (at a low MOI) was added to the cells. After 48 h at 33°C, cells were analyzed by IF as described above.

## Generation of iPSC-derived astrocytes

Astrocytes were differentiated from wild-type human iPSCs human iPSCs (STCi003-A, STEMCELL Technologies) following a previously published protocol ^73^, with minor modifications. Briefly, iPSCs were dissociated into single cells using Accutase (Thermo Fisher Scientific) and seeded at 1.9 × 10^6^ cells per well in Geltrex-coated 6-well plates (Geltrex, Thermo Fisher Scientific) in mTeSR Plus (STEMCELL Technologies) supplemented with 10 μM ROCK inhibitor (Y-27632, StemMACS). The following day, the medium was replaced with ROCK inhibitor-free mTeSR Plus, and neural differentiation was initiated (day 0) once cultures reached at least 90% confluence.

Neural induction and patterning were performed in N2 medium, consisting of DMEM/F12 ([Thermo Fisher Scientific]) and Neurobasal Plus (Thermo Fisher Scientific) (1:1), supplemented with 1% N2 (Thermo Fisher Scientific), 1% GlutaMAX (Thermo Fisher Scientific), 1% MEM non-essential amino acids (Thermo Fisher Scientific), 0.2% penicillin-streptomycin (Thermo Fisher Scientific). The medium was supplemented with 100 ng/mL Noggin (Miltenyi) from days 0–10, 10 μM SB431542 (StemMACS) from days 0–4, 300 ng/mL SHH-C24II (Miltenyi) from days 1–6 and 3 μM CHIR99021 (StemMACS) from days 3–10. Medium was replaced daily from days 0–3 and every other day thereafter until day 11. At this stage, cells were dissociated using Accutase and replated at 7 × 10^6^ cells per well in Geltrex-coated 6-well plates in NPC medium (Neurobasal Plus supplemented with 20 ng/mL FGF2 (Peprotech) and 20 ng/mL EGF (Thermo Fisher Scientific), containing 3 μM CHIR99021 and 10 μM ROCK inhibitor. CHIR99021 was maintained until day 13, after which cells were cultured in NPC medium with daily medium changes. NPCs were passaged on day 18 and every 7 days thereafter at the same density, with 10 μM ROCK inhibitor added at each passage.

Following at least two passages, NPCs were dissociated 7 days after the last passage and seeded at 15,000 cells/cm^2^ on Geltrex-coated plates in NPC medium supplemented with 10 μM ROCK inhibitor. The following day, the medium was replaced with astrocyte differentiation medium (Astrocyte Medium, Innoprot) which was subsequently refreshed every other day. Cells were passaged using Accutase on days 7, 14 and 21 of astrocyte differentiation and reseeded at 15,000 cells/cm^2^ in the presence of 10 μM ROCK inhibitor. At day 28 of astrocyte differentiation, cells were either used for experiments or cryopreserved in CryoStor CS10 (STEMCELL Technologies). For subsequent experiments, cryopreserved astrocytes were thawed and seeded at 15,000 cells/cm^2^ in Astrocyte Medium supplemented with 10 μM ROCK inhibitor, which was removed by medium replacement the following day.

## Generation of THP1 and iPSC-derived KO cells by Cas9 RNP nucleofection

KO cells were generated as described previously ^74^. Briefly, 1 × 10^6^ cells were transfected with the HiFi Cas9 Nuclease V3 (IDT)/gRNA complex (80 pmol/300 pmol) (Lonza) with a mix of 3 different C1orf54-targeting sgRNAs: C1orf54.AA (5′-ACGTGCTGTTTCAAGACTAA-3′), C1orf54.AB(5′-CTTTGCTGTGCCACTTATCC-3′), C1orf54.AC(5′-CCTGTCCTCTGACTCAAATA-3′) or Non-targeting (NT) control (5′-ACGGAGGCTAAGCGTCGCAA-3′), using the Amaxa 4D-Nucleofector Human Activated T Cell P3 Lonza Kit (Lonza #V4XP-3032), pulse code EO-115 for THP1 cells and DS-150 for iPSC-derived astrocytes. The sgRNA pool was obtained by adding 100 pmol of each sgRNA (C1orf54.AA, AB and AC) to generate the Cas9 Nuclease V3 gRNA complex. The total cell number and viability were recorded at 4, 6 and 10 days post-nucleofection to document electroporation-associated toxicity. The cells were used for further experiments after 10 days. KO efficiency was assessed by flow cytometry as described above.

## Analysis of OC43-Lab and PHEV replication in PK-15 cells

1.8 × 10^5^ cells per well were seeded in 12-well plates. Cells were infected with authentic PHEV of OC43-Lab (at a low MOI) for 2 h at 33°C. Viral inoculum was removed, cells were washed three times and 1 mL DMEM-2% FBS was added per well. Supernatants were harvested at 2, 24, and 48 h pi and viral RNA was isolated using the NZY Viral RNA Isolation Kit (NZYtech). Quantification of viral RNA was done using the *Taq*Path 1-Step RT–qPCR Master Mix (Applied Biosystems) and previously described primers and probe ^53^.

## Statistical analysis

Flow cytometry data were analyzed with FlowJo^TM^ v10.10.0 software (BD Life Science). Calculations were all performed with Microsoft Excel 365. GraphPad Prism 11 for Mac was used to generate figures and for statistical analysis (GraphPad Software). Statistical significance between different conditions was calculated using the tests indicated in the corresponding figure legends.

---

**Extended Data Figure 1.**
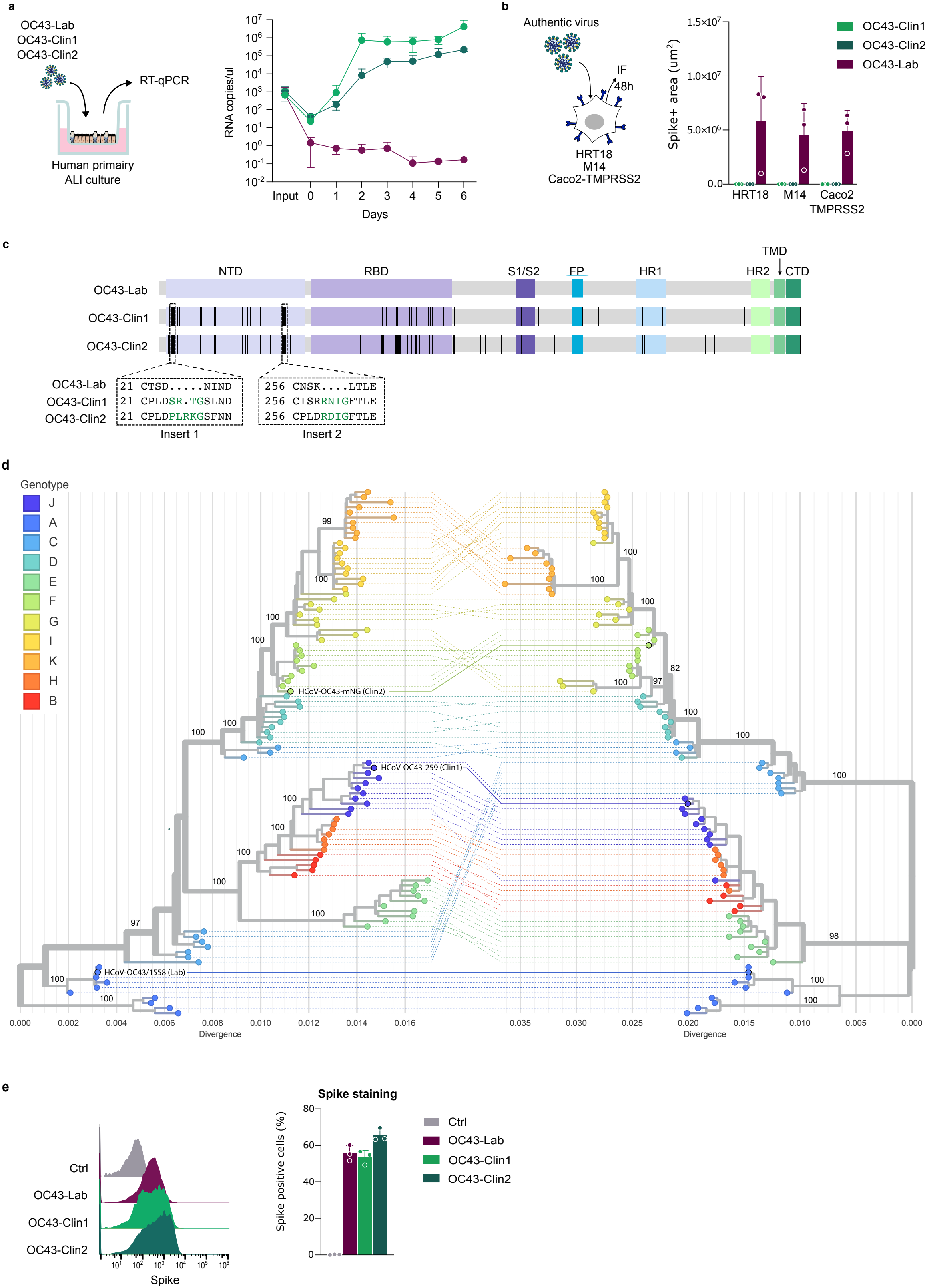
Characterization of OC43 viral strains. **a. OC43 replication in human primary nasal epithelial cells (hNECs)**. hNECs were exposed to OC43-Lab, OC43-Clin1 and OC43-Clin2 for 2 h. Viral RNA copies in the supernatant of HNECs were quantified by RT-qPCR up to 6 days pi. The input is indicated. Data are mean ± SD of n=3 independent experiments. **b. OC43 replication in three human cell lines**. HRT18, M14 and Caco2-TMPRSS2 cells were infected with OC43-Lab, OC43-Clin1 and OC43-Clin2 viruses. Infection was quantified by IF (spike+ area) at 48h pi. Data are mean ± SD of n=3 independent experiments. **c. Alignment of OC43-Lab, OC43-Clin1 and OC43-Clin2 spikes.** NTD: N-terminal Domain. RBD: putative Receptor binding domain. FP: Fusion-peptide. S1/S2 cleavage site is indicated. HR1/2: Heptad-Repeat 1/2. TMD: Transmembrane Domain. CTD: C-terminal domain. Black: mismatch, boxed text: amino-acids of the two inserts present in OC43-Clin1 and OC43-Clin2 strains. **d. Tanglegram of HCoV-OC43 complete-genome and spike phylogenies.** Midpoint-rooted maximum-likelihood trees (n = 103) were reconstructed in IQ-TREE v3 (1000 ultrafast bootstrap replicates) from complete genomes (left) and spike coding sequences (right). Bootstraps values are shown on the main branches, and horizontal axes indicate substitutions per site (divergence). Colors denote OC43 genotypes (A-K). Dashed lines connect matching taxa between trees, whereas solid lines and bold black tip circles highlight the three isolates studied here: OC43-Lab, OC43-Clin1 and OC43-Clin2. Note that both phylogenies include sequences with evidence of recombination as detected by RDP5. **e. Surface expression of OC43 spikes.** Surface expression of indicated spike constructs in transfected 293T cells assessed by flow cytometry. Representative histogram (left), mean ± SD of n:3 independent experiments (right).

**Extended Data Figure 2.**
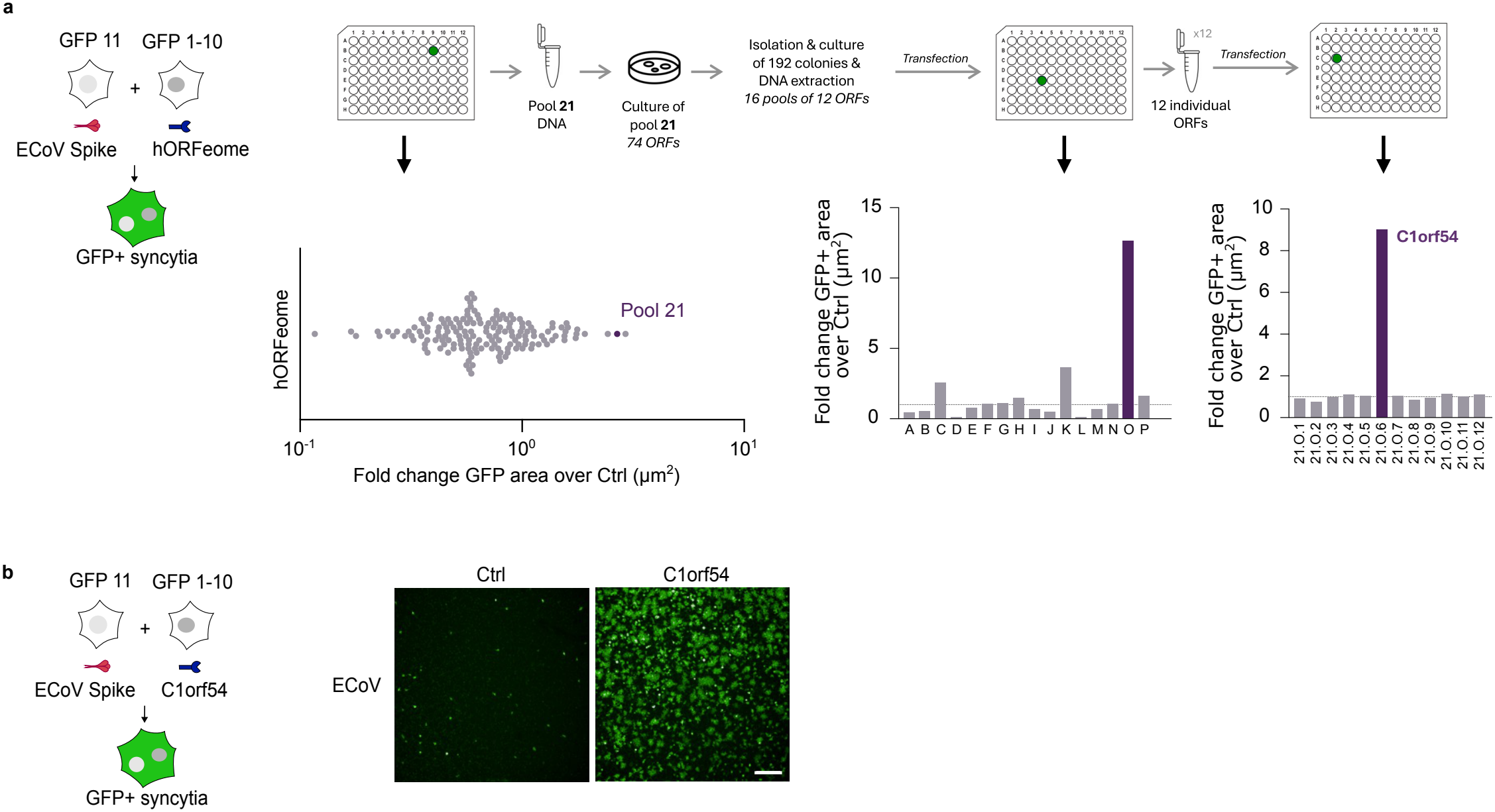
Screening of the human ORFeome. **a.** The library contains approximately 14,000 unique, fully sequenced ORFs. It is divided into 163 pools, each containing approximately 90 ORFs. The library was transfected in 293T GFP 1-10 cells, whereas 293T GFP 11 cells were transfected with plasmids expressing OC43-Lab, OC43-Clin1 or ECoV spikes. Upon coculture, three pools gave a high GFP signal with ECoV spike. After deconvolution of the positive pools into sub-pools of 12 ORFs, individual ORFs were assayed. **b.** A single clone, C1orf54, triggered high fusion with ECoV and OC43 spikes (see Fig. 1). Scale bar = 400 μm.

**Extended Data Figure 3 (related to Figure 1).**
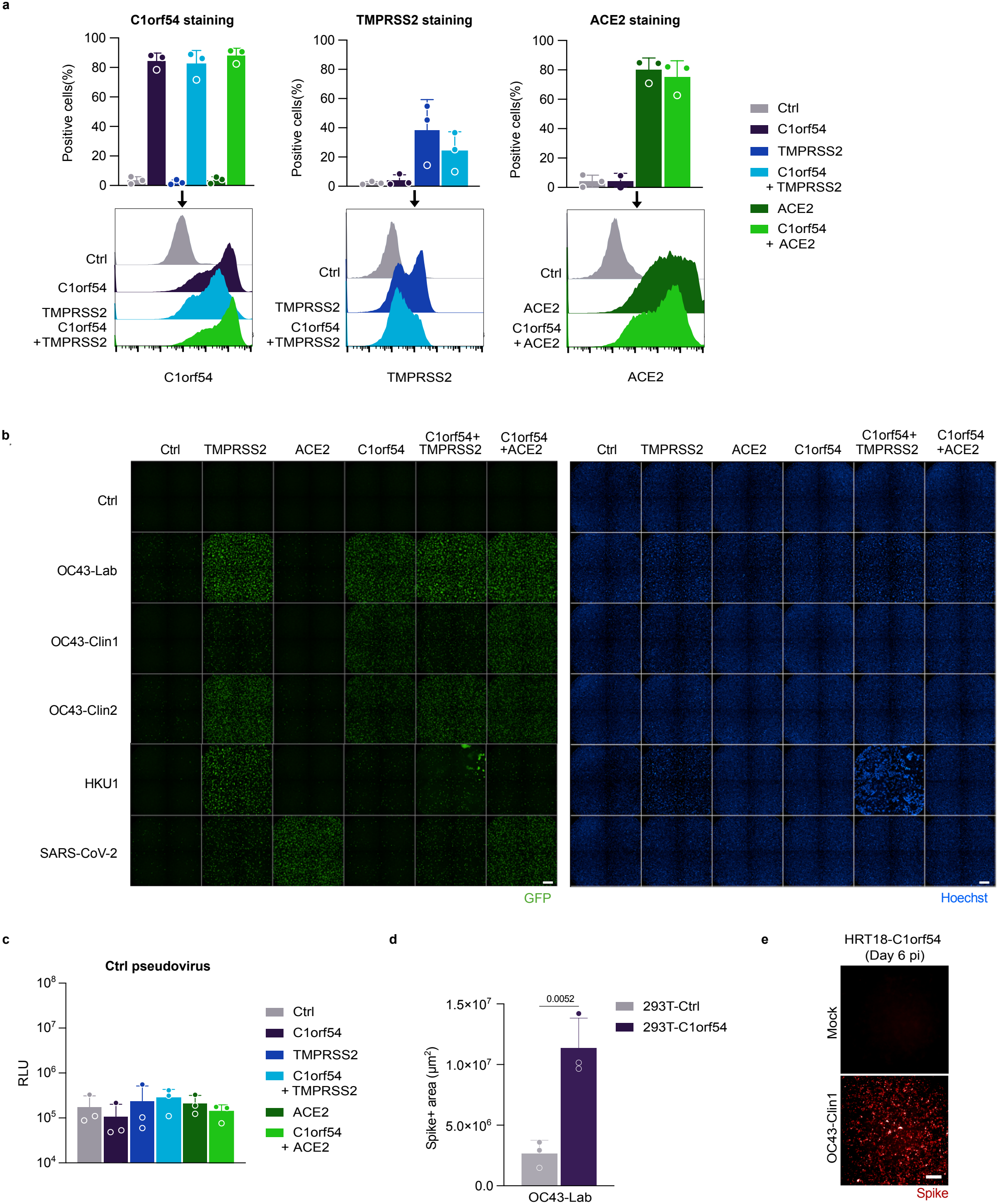
C1orf54 is an OC43 entry factor. **a. Surface expression of C1orf54, TMPRSS2 and ACE2.** 293T GFP 1–10 cells were transfected with control (Ctrl), C1orf54, TMPRSS2, or ACE2 plasmids. Surface expression of C1orf54, TMPRSS2, and ACE2 was assessed by flow cytometry. The three proteins do not interfere with each other’s surface expression. Upper panels: One representative out of n=3 independent experiments. Lower panels: Data are mean ± SD of n=3 independent experiments. **b. C1orf54 triggers OC43 spike fusion.** 293T GFP 11 cells were transfected with either OC43-Lab, -Clin1, -Clin2, HKU1A or SARS-CoV-2 (SC2) spike or control plasmids. 293T GFP 1-10 cells were transfected with Ctrl, C1orf54, TMPRSS2 or ACE2 plasmids. 293T GFP 1-10 and GFP11 cells were mixed and fusion was quantified after 24h by measuring the GFP area. One representative image from n=3 independent experiments. Left panel: GFP signal. Right panel: Hoechst signal (cell nuclei). Scale bar: 400 μm. **c. C1orf54 does not impact background entry of a control pseudovirus.** 293T cells transfected with Ctrl, C1orf54, TMPRSS2 or ACE2 plasmids were infected with a luciferase-encoding non-enveloped pseudovirus. Luciferase activity at 48 h post-infection (pi) in relative light units (RLU). Data are mean ± SD from n=3 independent experiments. **d. OC43-Lab infection of 293T cells.** 293T-Ctrl and 293T-C1orf54 cells were infected with OC43-Lab. Infection was assessed by measuring spike+ area at 48h pi. **e.** Representative image of spike+ cells (6 days pi) in HRT18-C1orf54 cells infected with OC43-Clin1.

**Extended Data Figure 4 (related to Figure 2).**
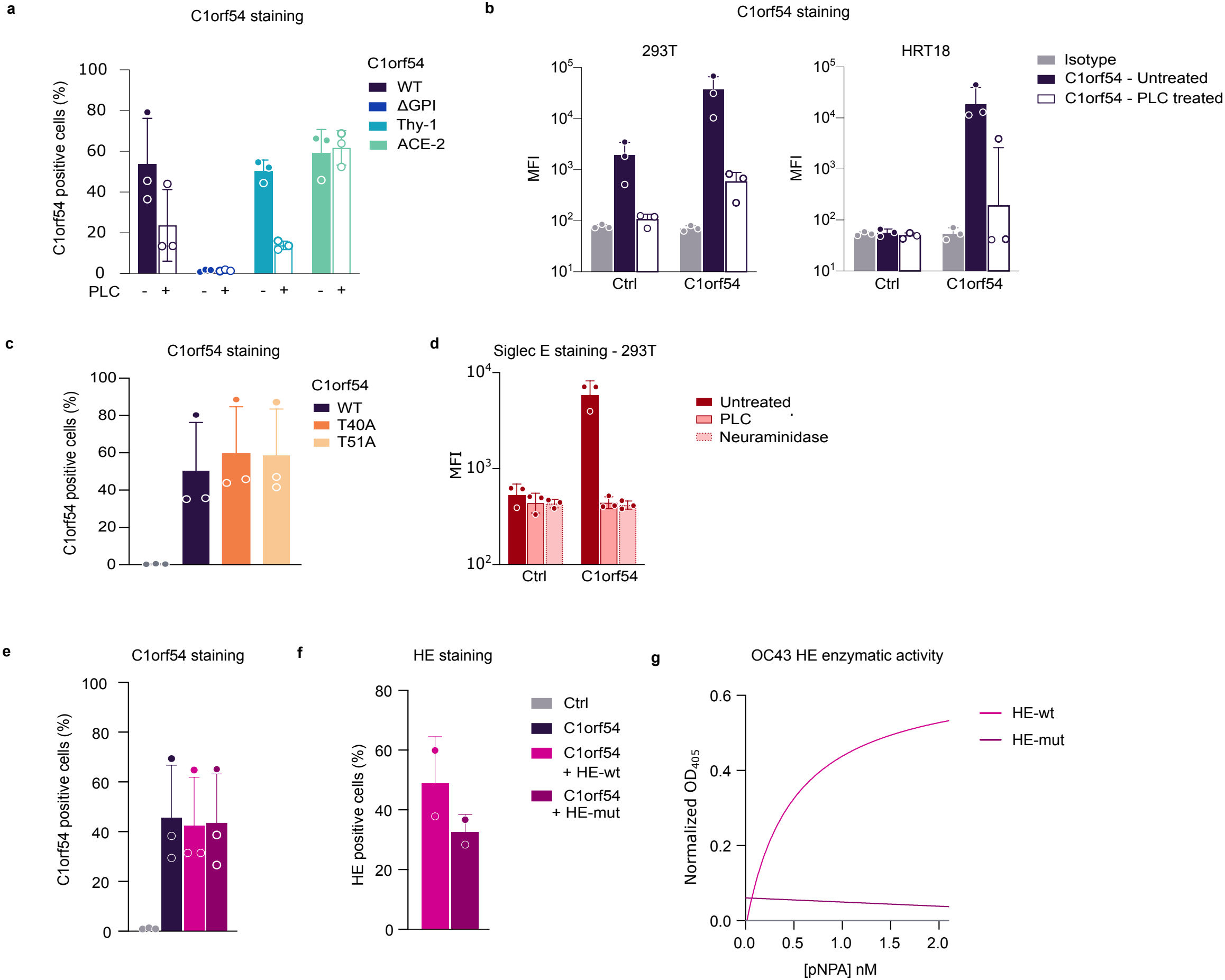
C1orf54 is a GPI-anchored sialylated protein. **a. Surface expression of membrane-anchoring C1orf54 mutants.** C1orf54 wild type (WT) is a 131 amino-acid (aa) protein. ΔGPI mutant: deleted of c-ter domain (last 25 aa). C1orf54-Thy1: c-ter domain replaced by the Thy1 GPI anchor. C1orf54-ACE2: c-ter domain replaced by the ACE2 transmembrane (TM) domain. Surface expression of C1orf54 constructs in transfected 293T cells assessed by flow cytometry. Cells were treated or not with Phospholipase C (PLC). **b. PLC decreases C1orf54 at the cell surface.** 293T and HRT18 cells were transduced with Ctrl or C1orf54 vectors. Cells were treated or not with PLC, stained with anti-C1orf54 pAb or isotype control and analyzed by flow cytometry. **c. Surface expression of C1orf54 proteins mutated at potential glycosylation sites.** C1orf54 T40A and T51A mutants were generated and their surface expression was assessed by flow cytometry. **d. PLC and neuraminidase abrogate Siglec E binding to C1orf54.** 293T-Ctrl or 29T-C1orf54 cells were treated or not with PLC or neuraminidase. Binding of Siglec E, that recognizes terminal sialic acids on glycosylated molecules, was assessed by flow cytometry. **e-g. Role of 9-O-acetylations in C1orf54-mediated entry.** 293T cells were transfected with plasmids encoding C1orf54 and OC43 Hemagglutinin Esterase wild-type enzyme (HE-wt) or catalytically inactive mutant (HE-mut). **e-f.** C1orf54 **(e)** and HE **(f)** surface levels were measured by flow cytometry. **g.** HE enzymatic activity was assessed by incubating the cells with various concentrations of a fluorescent substrate and measurement with a fluorometer. **a-g.** Data are mean ± SD of n=3 (**a-e**) or n=2 (**f-g**) independent experiments.

**Extended Data Figure 5.**
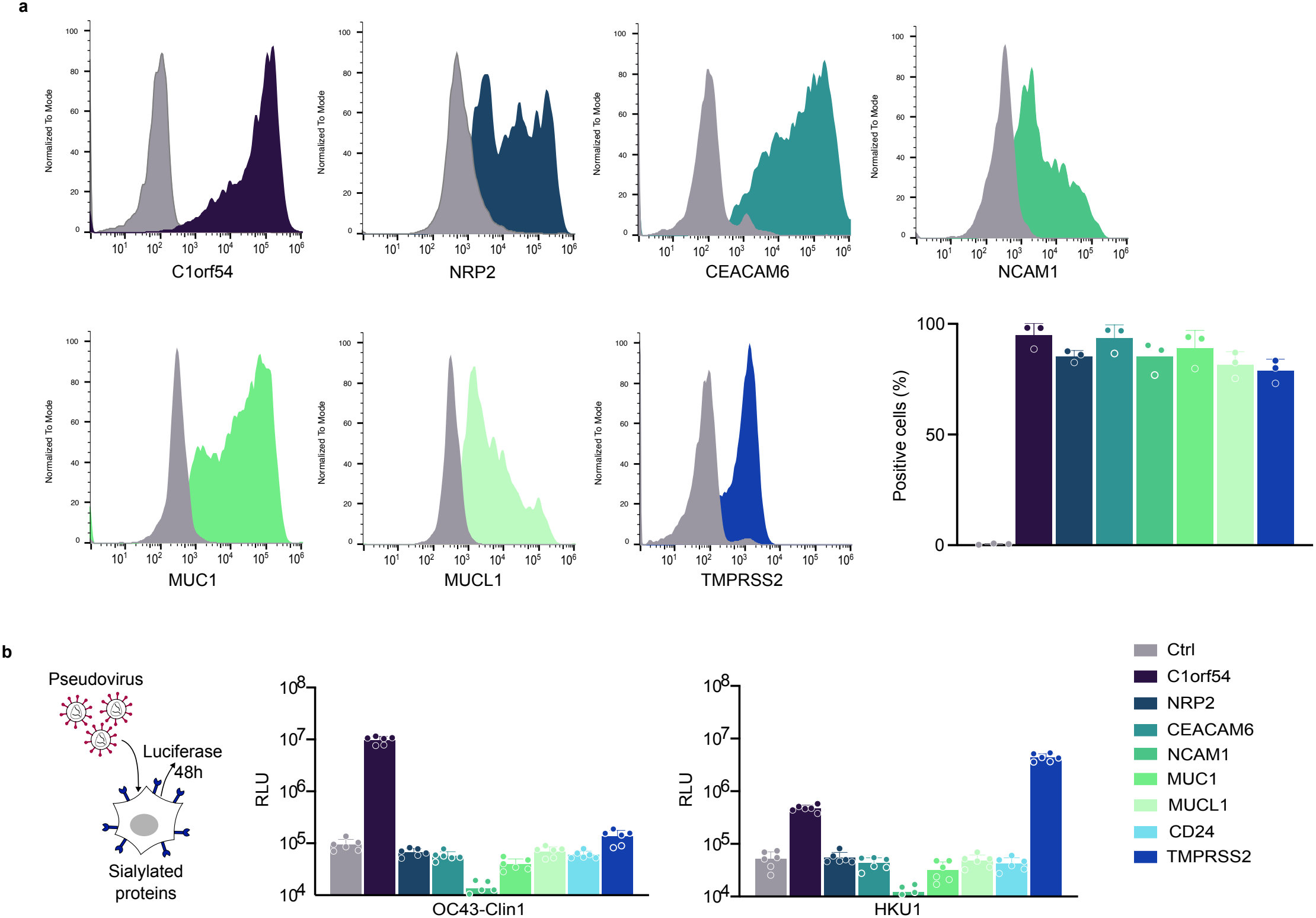
Role of other sialylated protein in OC43 entry. **a. Surface expression of a panel of sialylated proteins.** 293T cells were transfected with plasmids encoding the indicated proteins. Surface expression was assessed by flow cytometry. Upper panels: One representative out of 3 independent experiments. Lower panel: Data are mean ± SD from n=3 independent experiments. **b. The proteins do not trigger OC43 or HKU1 pseudovirus entry.** 293T cells transfected with the indicated plasmids were infected with OC43-Clin1 or HKU1A pseudoviruses. Luciferase activity at 48 h post-infection (pi) in relative light units (RLU). Data are mean ± SD from n=3 independent experiments.

**Extended Data Figure 6 (related to Figure 3).**
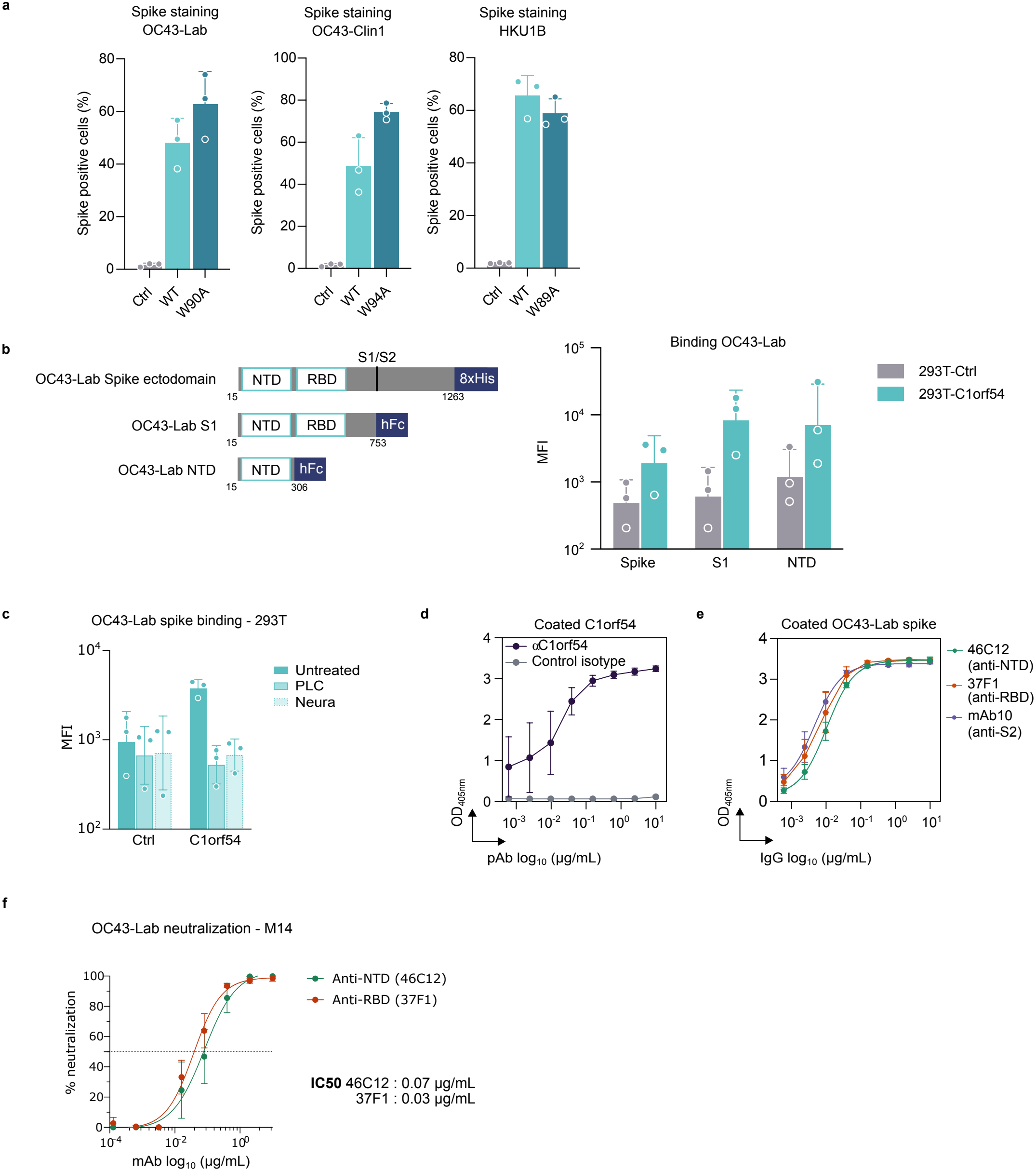
OC43 spike binds C1orf54. **a. Role of the N-terminal domain (NTD) of OC43 or HKU1 spikes in the interaction with C1orf54.** 293T cells were transfected with plasmids encoding wild type (WT) OC43-Lab, OC43-Clin1 and HKU1B spikes and the W90A, W94A and W89A mutants, respectively. Spike surface expression was assessed by flow cytometry. **b. Binding of soluble OC43 Spike, S1 and NTD domains to C1orf54**. Left: scheme of the three OC43 spike-derived recombinant proteins. Right: 293T-Ctrl or 293T-C1orf54 cells were incubated with OC43-Lab spike, S1 or NTD (10 μg/mL). Binding was quantified by flow cytometry. **c. Neuraminidase and PLC abrogate OC43 spike binding to C1orf54.** 293T-C1orf54 cells were treated or not with PLC or neuraminidase, and OC43-Lab spike binding was assessed by flow cytometry. **d. Binding of anti-C1orf54 pAbs on immobilized C1orf54 by ELISA.** An isotypic polyclonal antibody was used as a control. **e. Binding of anti-OC43 mAb on immobilized OC43 spikes by ELISA.** Mabs targeting the NTD (46C12), RBD (37F1) or S2 (mAb10) were used. **f. Anti-OC43 activity of mAbs.** The anti-NTD (46C12), and anti-RBD (37F1) mAbs at the indicated doses were preincubated with OC43-Lab before infection of M14 cells. IC50: Inhibitory concentration 50%. Data are mean ± SD from n=3 independent experiments.

**Extended Data Figure 7 (related to Figure 4).**
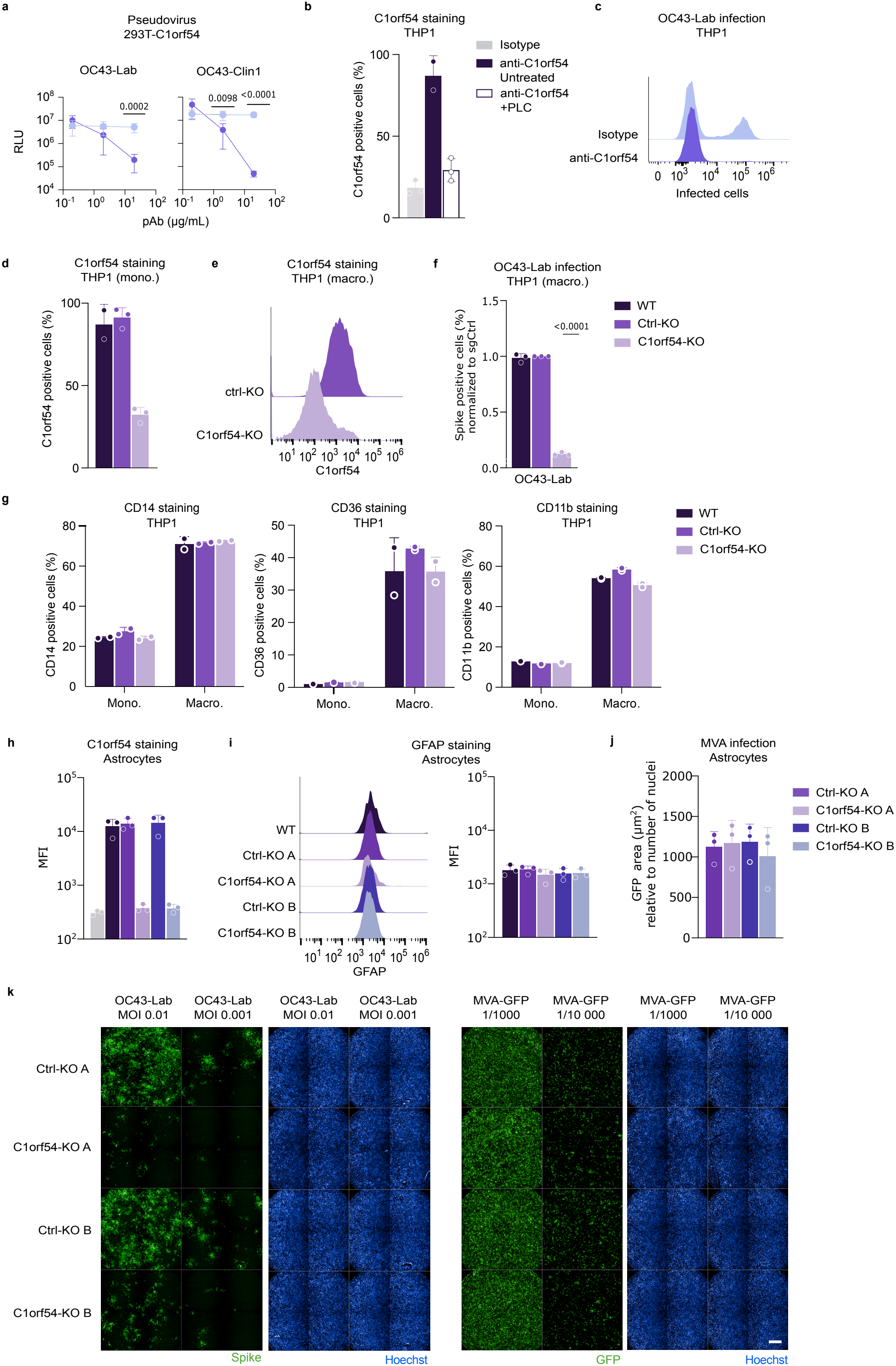
Role of endogenous C1orf54. **a. Neutralizing activity of the anti-C1orf54 pAb in 293T-C1orf54 cells.** 293T-C1orf54 cells treated with indicated concentrations of anti-C1orf54 or control (isotype) pAbs were infected with OC43-Lab and OC43-Clin1 pseudovirus. Infection was quantified at 48 h pi (RLU). **b. C1orf54 expression in THP1 cells.** Cells were treated or not with PLC and surface levels of C1orf54 were measured by flow cytometry. **c. Neutralizing activity of the anti-C1orf54 pAb in THP1 cells.** THP1 cells treated with anti-C1orf54 or control (isotype) pAbs (0.4 µg/ml) were infected with authentic OC43-Lab. Infection was quantified at 48 h pi by flow cytometry. One representative experiment out of n=3 independent experiments is shown. **d. C1orf54 KO in THP1 cells.** THP1-C1orf54-KO or THP1-Ctrl-KO were generated by CRISPR-Cas9 targeting and surface levels of C1orf54 were measured by flow cytometry. **e. Surface levels of C1orf54 in THP1 differentiated macrophages.** Surface levels of C1orf54 were measured by flow cytometry. One representative experiment is shown. **f. OC43 infection in THP1 differentiated macrophages.** THP1-C1orf54-KO or THP1-Ctrl-KO were differentiated into macrophages and infected with authentic OC43-Lab. Infection was quantified at 48 h pi by IF (spike+ cells normalized to Ctrl-KO cells). **g. Surface levels of differentiation markers (CD14, CD36 and CD11b) in undifferentiated and differentiated THP1 macrophages. h. C1orf54 KO in iPSC-derived human astrocytes.** Two independent C1orf54 KO (A and B) were generated by CRISPR-Cas9 targeting and surface levels of C1orf54 were measured by flow cytometry. **i. Levels of astrocyte marker GFAP in WT, Ctrl or C1orf54 KO astrocytes.** Levels of GFAP was measured by flow cytometry (left). Data are mean ± SD of 3 independent experiments (right). **j. MVA infection in Ctrl or C1orf54 KO astrocytes.** Cells were infected with MVA-GFP. Infection was quantified at 20h h pi by IF (GFP+ cells). **k.** representative images of infection by OC43-Lab and MVA-GFP in Ctrl or C1orf54 KO astrocytes. Scale bar: 400 μm. **Statistical analysis. a.** Two-way ANOVA on log transformed data with Šidák’s mutiple comparison test compared to isotype. **f.** One-way ANOVA on log-transformed data with Dunnett’s multiple comparisons compared to Ctrl-KO cells. Data are mean ± SD from n=3 independent experiments.

**Extended Data Figure 8 (related to Figure 5).**
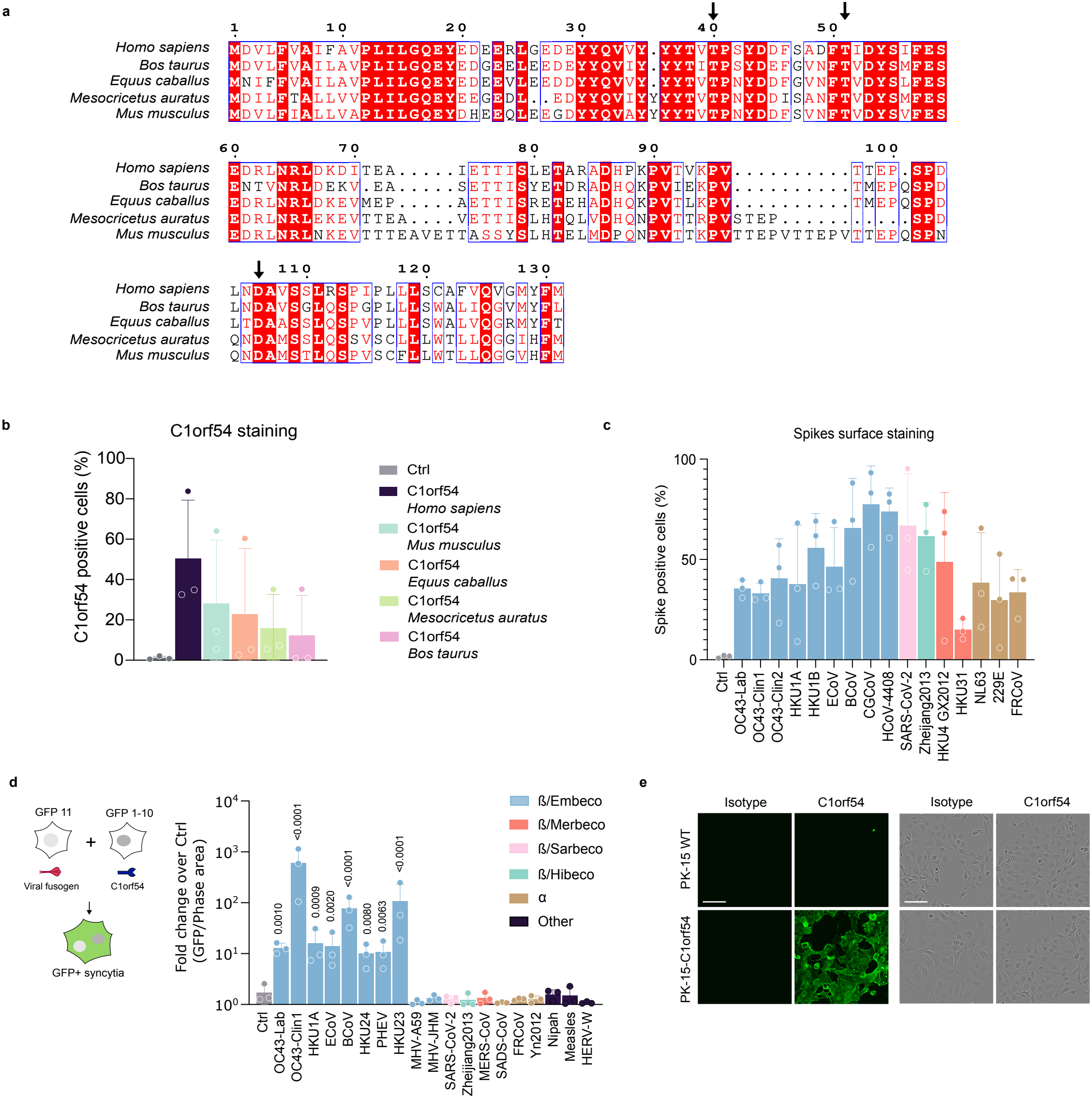
C1orf54 is a broad binding receptor for embecoviruses. **a. Sequence alignment of human and animal C1orf54.** The arrows indicate the two putative glycosylation residues (T40 and T51) and the ω site (D106) potentially involved in GPI-anchoring of the protein. **b. Surface expression of human and animal C1orf54.** The protein from the indicated species were expressed in 293T cells and surface levels were measured by flow cytometry with anti-C1orf54 pAb. Data are mean ± SD of <u>n=</u>3 independent experiments. **c. Surface expression of a panel of coronavirus spikes.** The indicated spikes were expressed in 293T cells and surface levels were measured by flow cytometry with a pan anti-spike antibody (mAb10). Data are mean ± SD of 3 independent experiments. **d. C1orf54 triggers embecovirus spike fusion.** 293T GFP 11 cells were transfected with plasmids encoding the indicated coronavirus spikes and fusogens from other viral species, or a control plasmid (Ctrl). 293T GFP 1-10 cells were transfected with C1orf54 or Ctrl plasmid. 293T GFP 1-10 and GFP11 cells were mixed and fusion was quantified after 24h by measuring the GFP area. Experimental design (left), Data are mean ± SD of 3 independent experiments, normalized to the background signal generated with the Ctrl plasmid. **e.** Expression of C1orf54 PK-15 transduced cells. A representative image is shown. **Statistical analysis.** One-way ANOVA on log-transformed data with Dunnett’s multiple comparisons compared to Ctrl.

## Notes

### Competing Interest Statement

The authors have declared no competing interest.

## References

1 Huang, X. et al. Human Coronavirus HKU1 Spike Protein Uses O-Acetylated Sialic Acid as an Attachment Receptor Determinant and Employs Hemagglutinin-Esterase Protein as a Receptor-Destroying Enzyme. Journal of Virology 89, 7202–7213 (2015). 10.1128/jvi.00854-15

2 Hulswit, R. J. G. et al. Human coronaviruses OC43 and HKU1 bind to 9-O-acetylated sialic acids via a conserved receptor-binding site in spike protein domain A. Proceedings of the National Academy of Sciences 116, 2681–2690 (2019). doi:10.1073/pnas.1809667116

3 Tortorici, M. A. &, et al. Structural basis for human coronavirus attachment to sialic acid receptors. Nature Struct. Mol. Biol. 26, 481–489 (2019).

4 Pronker, M. F. et al. Sialoglycan binding triggers spike opening in a human coronavirus. Nature (2023). 10.1038/s41586-023-06599-z

5 Hassan, Z. et al. OC43 clinical isolate spike proteins have distinct carbohydrate-binding properties. Nature Communications 17, 6509 (2026). 10.1038/s41467-026-73186-x

6 Creutznacher, R. et al. Spike and host glycan determinants of HKU1 airway tropism. Biorxiv, 2026.2008.2005.741156 (2026). 10.64898/2026.08.05.741156

7 Saunders, N. et al. TMPRSS2 is a functional receptor for human coronavirus HKU1. Nature 624, 207–214 (2023). 10.1038/s41586-023-06761-7

8 Su, S. et al. Epidemiology, Genetic Recombination, and Pathogenesis of Coronaviruses. Trends in Microbiology 24, 490–502 (2016). 10.1016/j.tim.2016.03.003

9 Cui, J., Li, F. & Shi, Z.-L. Origin and evolution of pathogenic coronaviruses. Nature Reviews Microbiology 17, 181–192 (2019). 10.1038/s41579-018-0118-9

10 Gorbalenya, A. E. et al. The species Severe acute respiratory syndrome-related coronavirus: classifying 2019-nCoV and naming it SARS-CoV-2. Nature Microbiology 5, 536–544 (2020). 10.1038/s41564-020-0695-z

11 Schultze, B. & Herrler, G. Bovine coronavirus uses N-acetyl-9-O-acetylneuraminic acid as a receptor determinant to initiate the infection of cultured cells. Journal of General Virology 73, 901–906 (1992). 10.1099/0022-1317-73-4-901

12 Tomris, I. et al. The HCoV-HKU1 N-Terminal Domain Binds a Wide Range of 9-O-Acetylated Sialic Acids Presented on Different Glycan Cores. ACS Infectious Diseases 10, 3880–3890 (2024). 10.1021/acsinfecdis.4c00488

13 Millet, J. K. & Whittaker, G. R. Host cell proteases: critical determinants of coronavirus tropism and pathogenesis. Virus Res. 202, 120–134 (2015).

14 Hoffmann, M. et al. SARS-CoV-2 Cell Entry Depends on ACE2 and TMPRSS2 and Is Blocked by a Clinically Proven Protease Inhibitor. Cell 181, 271–280.e278 (2020). 10.1016/j.cell.2020.02.052

15 Li, W. et al. Angiotensin-converting enzyme 2 is a functional receptor for the SARS coronavirus. Nature 426, 450–454 (2003). 10.1038/nature02145

16 Hofmann, H. et al. Human coronavirus NL63 employs the severe acute respiratory syndrome coronavirus receptor for cellular entry. Proceedings of the National Academy of Sciences 102, 7988–7993 (2005). 10.1073/pnas.0409465102

17 Raj, V. S. et al. Dipeptidyl peptidase 4 is a functional receptor for the emerging human coronavirus-EMC. Nature 495, 251–254 (2013). 10.1038/nature12005

18 Yeager, C. L. et al. Human aminopeptidase N is a receptor for human coronavirus 229E. Nature 357, 420–422 (1992). 10.1038/357420a0

19 Bakkers, M. J. G. et al. Betacoronavirus Adaptation to Humans Involved Progressive Loss of Hemagglutinin-Esterase Lectin Activity. Cell Host & Microbe 21, 356–366 (2017). 10.1016/j.chom.2017.02.008

20 Matrosovich, M., Herrler, G. & Klenk, H. D. in SialoGlyco Chemistry and Biology II: Tools and Techniques to Identify and Capture Sialoglycans (eds Rita Gerardy-Schahn, Philippe Delannoy, & Mark von Itzstein) 1–28 (Springer International Publishing, 2015).

21 Wasik Brian, R., et al. Distribution of O-Acetylated Sialic Acids among Target Host Tissues for Influenza Virus. mSphere 2, 10.1128/msphere.00379-00316 (2017). 10.1128/msphere.00379-16

22 Linden, S. K., Sutton, P., Karlsson, N. G., Korolik, V. & McGuckin, M. A. Mucins in the mucosal barrier to infection. Mucosal Immunology 1, 183–197 (2008). 10.1038/mi.2008.5

23 Rose, M. C. & Voynow, J. A. Respiratory Tract Mucin Genes and Mucin Glycoproteins in Health and Disease. Physiological Reviews 86, 245–278 (2006). 10.1152/physrev.00010.2005

24 Shirato, K., Kawase, M. & Matsuyama, S. Wild-type human coronaviruses prefer cell-surface TMPRSS2 to endosomal cathepsins for cell entry. Virology 517, 9–15 (2018). 10.1016/j.virol.2017.11.012

25 Dijkman, R. et al. Isolation and Characterization of Current Human Coronavirus Strains in Primary Human Epithelial Cell Cultures Reveal Differences in Target Cell Tropism. Journal of Virology 87, 6081–6090 (2013). doi:10.1128/JVI.03368-12

26 Mousseau, G. et al. Sodium-dependent phosphate transporter PiT1/SLC20A1 as the receptor for the endogenous retroviral envelope syncytin-B involved in mouse placenta formation. Journal of Virology 98, e00915–00924 (2024). doi:10.1128/jvi.00915-24

27 Béguin, A. et al. The human endogenous retroviral envelope HEMO protein interacts with BACE2: Novel partnership acquired in the primate lineage. Proceedings of the National Academy of Sciences 122, e2515527122 (2025). doi:10.1073/pnas.2515527122

28 Le Coupanec, A. et al. Cleavage of a Neuroinvasive Human Respiratory Virus Spike Glycoprotein by Proprotein Convertases Modulates Neurovirulence and Virus Spread within the Central Nervous System. PLOS Pathogens 11, e1005261 (2015). 10.1371/journal.ppat.1005261

29 Stodola, J. K., Dubois, G., Le Coupanec, A., Desforges, M. & Talbot, P. J. The OC43 human coronavirus envelope protein is critical for infectious virus production and propagation in neuronal cells and is a determinant of neurovirulence and CNS pathology. Virology 515, 134–149 (2018). 10.1016/j.virol.2017.12.023

30 Atlas, P. https://www.proteinatlas.org/ENSG00000118292-C1orf54.

31 Xie, H. et al. Tubular epithelial C1orf54 mediates protection and recovery from acute kidney injury. Journal of Cellular and Molecular Medicine 22, 4985–4996 (2018). 10.1111/jcmm.13765

32 Glycosmos. https://glycosmos.org/glycoproteins/Q8WWF1.

33 Glygen. https://www.glygen.org/Siteview/Q8WWF1/51#Glycosylation.

34 Zhang, J. Q., Biedermann, B., Nitschke, L. & Crocker, P. R. The murine inhibitory receptor mSiglec-E is expressed broadly on cells of the innate immune system whereas mSiglec-F is restricted to eosinophils. European Journal of Immunology 34, 1175–1184 (2004). 10.1002/eji.200324723

35 Buchrieser, J. et al. Temperature-dependent replication and sensitivity to innate immunity of human coronavirus HKU1. Nature Communications 17, 9118 (2026). 10.1038/s41467-026-75779-y

36 Daly, J. L. et al. Neuropilin-1 is a host factor for SARS-CoV-2 infection. Science 370, 861–865 (2020). 10.1126/science.abd3072

37 Ishitoku, M. et al. Tumor Necrosis Factor and Interleukin-1β Upregulate NRP2 Expression and Promote SARS-CoV-2 Proliferation. Viruses 15, 1498 (2023).

38 Al-Khinji, A. Exploring the interactions of integrins and CEACAM6 (Review). Exp Ther Med 30, 237 (2025). 10.3892/etm.2025.12986

39 Lenman, A. et al. Human Adenovirus 52 Uses Sialic Acid-containing Glycoproteins and the Coxsackie and Adenovirus Receptor for Binding to Target Cells. PLOS Pathogens 11, e1004657 (2015). 10.1371/journal.ppat.1004657

40 Hazra, R., Chattopadhyay, S., Mallick, A., Gayen, S. & Roy, S. Unravelling CD24-Siglec-10 pathway: Cancer immunotherapy from basic science to clinical studies. Immunology 173, 442–469 (2024). 10.1111/imm.13847

41 Wang, C. et al. Antigenic structure of the human coronavirus OC43 spike reveals exposed and occluded neutralizing epitopes. Nature Communications 13, 2921 (2022). 10.1038/s41467-022-30658-0

42 Morfopoulou, S. et al. Human Coronavirus OC43 Associated with Fatal Encephalitis. New England Journal of Medicine 375, 497–498 (2016). 10.1056/NEJMc1509458

43 Nilsson, A., Edner, N., Albert, J. & Ternhag, A. Fatal encephalitis associated with coronavirus OC43 in an immunocompromised child. Infectious Diseases 52, 419–422 (2020). 10.1080/23744235.2020.1729403

44 Bonavia, A., Arbour, N., Yong, V. W. & Talbot, P. J. Infection of primary cultures of human neural cells by human coronaviruses 229E and OC43. Journal of Virology 71, 800–806 (1997). 10.1128/jvi.71.1.800-806.1997

45 Liu, J. et al. Human coronavirus OC43 infection in human cerebral organoids: novel insights on pathogenesis and potential therapeutic interventions. Journal of Biomedical Science 32, 96 (2025). 10.1186/s12929-025-01193-z

46 Vijgen, L. et al. Complete Genomic Sequence of Human Coronavirus OC43: Molecular Clock Analysis Suggests a Relatively Recent Zoonotic Coronavirus Transmission Event. Journal of Virology 79, 1595–1604 (2005). 10.1128/jvi.79.3.1595-1604.2005

47 Thorp Edward, B. & Gallagher Thomas, M. Requirements for CEACAMs and Cholesterol during Murine Coronavirus Cell Entry. Journal of Virology 78, 2682–2692 (2004). 10.1128/jvi.78.6.2682-2692.2004

48 Miura Hideka, S., Nakagaki, K. & Taguchi, F. N-Terminal Domain of the Murine Coronavirus Receptor CEACAM1 Is Responsible for Fusogenic Activation and Conformational Changes of the Spike Protein. Journal of Virology 78, 216–223 (2004). 10.1128/jvi.78.1.216-223.2004

49 Li, Z. et al. Synthetic O-acetylated sialosides facilitate functional receptor identification for human respiratory viruses. Nature Chemistry 13, 496–503 (2021). 10.1038/s41557-021-00655-9

50 Song, J. et al. BRO is a proteinaceous binding receptor for human coronavirus OC43. Biorxiv, 2026.2011.2018.767413 (2026). 10.64898/2026.11.18.767413

51 Rajah, M. M. et al. SARS-CoV-2 Alpha, Beta, and Delta variants display enhanced Spike-mediated syncytia formation. The EMBO Journal 40, e108944 (2021). 10.15252/embj.2021108944

52 Planas, D. et al. Resistance of Omicron subvariants BA.2.75.2, BA.4.6, and BQ.1.1 to neutralizing antibodies. Nature Communications 14, 824 (2023). 10.1038/s41467-023-36561-6

53 Dufloo, J. et al. Dipeptidase 1 is a functional receptor for a porcine coronavirus. Nature Microbiology 10, 2981–2996 (2025). 10.1038/s41564-025-02111-7

54 Dufloo, J., Andreu-Moreno, I., Moreno-García, J., Valero-Rello, A. & Sanjuán, R. Receptor-binding proteins from animal viruses are broadly compatible with human cell entry factors. Nature Microbiology 10, 405–419 (2025). 10.1038/s41564-024-01879-4

55 Fernández, I. et al. Structural basis of TMPRSS2 zymogen activation and recognition by the HKU1 seasonal coronavirus. Cell (2024). 10.1016/j.cell.2024.06.007

56 Buchrieser, J. et al. Syncytia formation by SARS-CoV-2-infected cells. The EMBO Journal 39, e106267 (2020). 10.15252/embj.2020106267

57 Brandler, S. et al. Preclinical Studies of a Modified Vaccinia Virus Ankara-Based HIV Candidate Vaccine: Antigen Presentation and Antiviral Effect. Journal of Virology 84, 5314–5328 (2010). 10.1128/jvi.02329-09

58 Matranga, C. B. et al. Enhanced methods for unbiased deep sequencing of Lassa and Ebola RNA viruses from clinical and biological samples. Genome Biol 15, 519 (2014). 10.1186/preaccept-1698056557139770

59 Bolger, A. M., Lohse, M. & Usadel, B. Trimmomatic: a flexible trimmer for Illumina sequence data. Bioinformatics 30, 2114–2120 (2014). 10.1093/bioinformatics/btu170

60 Li, D. et al. MEGAHIT v1.0: A fast and scalable metagenome assembler driven by advanced methodologies and community practices. Methods 102, 3–11 (2016). 10.1016/j.ymeth.2016.02.020

61 Buchfink, B., Xie, C. & Huson, D. H. Fast and sensitive protein alignment using DIAMOND. Nature Methods 12, 59–60 (2015). 10.1038/nmeth.3176

62 Thi Nhu Thao, T., et al. Rapid reconstruction of SARS-CoV-2 using a synthetic genomics platform. Nature 582, 561–565 (2020). 10.1038/s41586-020-2294-9

63 Coley Scott, E., et al. Recombinant Mouse Hepatitis Virus Strain A59 from Cloned, Full-Length cDNA Replicates to High Titers In Vitro and Is Fully Pathogenic In Vivo. Journal of Virology 79, 3097–3106 (2005). 10.1128/jvi.79.5.3097-3106.2005

64 Katoh, K. & Standley, D. M. MAFFT Multiple Sequence Alignment Software Version 7: Improvements in Performance and Usability. Molecular Biology and Evolution 30, 772–780 (2013). 10.1093/molbev/mst010

65 Martin, D. P. et al. RDP5: a computer program for analyzing recombination in, and removing signals of recombination from, nucleotide sequence datasets. Virus Evolution 7, veaa087 (2021). 10.1093/ve/veaa087

66 Kalyaanamoorthy, S., Minh, B. Q., Wong, T. K. F., von Haeseler, A. & Jermiin, L. S. ModelFinder: fast model selection for accurate phylogenetic estimates. Nature Methods 14, 587–589 (2017). 10.1038/nmeth.4285

67 Nguyen, L.-T., Schmidt, H. A., von Haeseler, A. & Minh, B. Q. IQ-TREE: A Fast and Effective Stochastic Algorithm for Estimating Maximum-Likelihood Phylogenies. Molecular Biology and Evolution 32, 268–274 (2015). 10.1093/molbev/msu300

68 Hoang, D. T., Chernomor, O., von Haeseler, A., Minh, B. Q. & Vinh, L. S. UFBoot2: Improving the Ultrafast Bootstrap Approximation. Molecular Biology and Evolution 35, 518–522 (2017). 10.1093/molbev/msx281

69 Hadfield, J. et al. Nextstrain: real-time tracking of pathogen evolution. Bioinformatics 34, 4121–4123 (2018). 10.1093/bioinformatics/bty407

70 Blachier, S. et al. Targeting ACE2 with a camelid antibody inhibits SARS-CoV-2 binding and has protective effects in vivo. Nature Communications 16, 10268 (2025). 10.1038/s41467-025-65144-w

71 Planchais, C. et al. Potent human broadly SARS-CoV-2-neutralizing IgA and IgG antibodies effective against Omicron BA.1 and BA.2. J Exp Med 219 (2022). 10.1084/jem.20220638

72 Lorin, V. & Mouquet, H. Efficient generation of human IgA monoclonal antibodies. Journal of Immunological Methods 422, 102–110 (2015). 10.1016/j.jim.2015.04.010

73 Tcw, J. et al. An Efficient Platform for Astrocyte Differentiation from Human Induced Pluripotent Stem Cells. Stem Cell Reports 9, 600–614 (2017). 10.1016/j.stemcr.2017.06.018

74 Prelli Bozzo, C., et al. Replication competent HIV-guided CRISPR screen identifies antiviral factors including targets of the accessory protein Nef. Nature Communications 15, 3813 (2024). 10.1038/s41467-024-48228-x

